# Temporal interference stimulation at human-realistic field strengths has weak effects on a layer-5 pyramidal neuron model and no detectable effect on a cortical network model

**DOI:** 10.64898/2026.12.17.774948

**Authors:** Vibin Parakkattu, Joshua W. Brown

**Author notes:** **Corresponding author:** Vibin Parakkattu.

## Abstract

**Objective:** Temporal interference (TI) stimulation aims to modulate deep brain regions non-invasively, but it produces fields below 1 V m^−1^ in the human brain. Little is known about their effects on an active cortical neuron or on an excitatory–inhibitory network, with or without spike-timing-dependent plasticity (STDP).

**Approach:** We simulated a reduced, 15-compartment layer-5b pyramidal neuron model, retuned within published parameter bounds, with and without a full axon arbor. We also simulated a port of a published 48-cell cortical network model, with and without pair-based STDP. We applied uniform TI fields (1 kHz carrier, 0–150 Hz beat, mainly 0.1–1000 V m^−1^) for 1 s to 30 min, with up to 1600 noisy repetitions per condition.

**Main results:** A quiescent neuron fired only at 205–239 V m^−1^ along its somatodendritic axis, and not at all across it up to 800 V m^−1^. At 0.5–1 V m^−1^ with a 20 Hz beat, a neuron firing at 40 Hz lost at most one spike in 30 min, and without noise the carrier alone changed firing at weaker fields than beats did. With noise, 95% confidence intervals lay within −1.31 to +0.65 spikes. A full axon arbor changed responses from about 60 V m^−1^ but reduced weak-field slowing by about 30%. We found no detectable network effect of weak fields after 1, 3 or 30 min. Without STDP, 95% confidence intervals lay within −2.51 to +4.57 spikes per pyramidal cell. With STDP, bistable firing increased variability 97-fold. Without noise, network spike trains diverged chaotically within 1 s.

**Significance:** At human-realistic strengths, the direct effects of TI on cortical pyramidal neurons are real but negligible and not stronger than those of the carrier alone. A cortical network does not detectably amplify them. Network effects of TI would require mechanisms not modeled here.

## 1. Introduction

Transcranial electrical stimulation (tES) passes weak currents through the scalp, but the electric fields it produces in the brain are small and strongest in superficial cortex. Measurements combined with calibrated current-flow models indicate that 2 mA produces cortical fields of about 0.8 V m^−1^ [1]. To reach deeper structures non-invasively, Grossman et al [2] introduced temporal interference (TI) stimulation. In TI, two electrode pairs deliver kilohertz currents at slightly different frequencies. Where the two fields overlap, their sum oscillates at the kilohertz carrier, and its amplitude envelope rises and falls at their difference frequency, the beat frequency. The region of strongest modulation can lie deep in the brain [2]. The method rests on the premise that the neuronal membrane acts as a low-pass filter: neurons cannot follow kilohertz fields directly, but they can follow a beat in the frequency range of neural activity [2].

In mice, TI activated hippocampal neurons while sparing the overlying cortex [2]. It has since been proposed as a possible new treatment for chronic pain [3] and Parkinson’s disease [4], and human studies have reported effects of TI on deep targets. For example, hippocampal TI modulated hippocampal activity and made episodic memories more accurate [5], and theta-burst TI of the striatum increased striatal activity and improved motor skill learning [6]. In awake macaques, however, TI mainly shifted the timing of spikes and left firing rates unchanged, and for the same current its effects were estimated to be about 80% weaker than those of conventional transcranial alternating current stimulation (tACS) [7]. What mechanism produces these effects at the field strengths that reach the human brain is still unclear.

How TI acts on neurons depends first on the field it produces. In finite-element head models, TI fields reached up to 383 V m^−1^ in a mouse brain, whereas optimized four-electrode montages in a human model produced 0.37 V m^−1^ in the pallidum, 0.24 V m^−1^ in the hippocampus and 0.57 V m^−1^ in motor cortex [8]. Deep regions thus received fields comparable to those of conventional tACS [8]. Head modeling also shows that, while deep targets receive an amplitude-modulated field, superficial cortex is exposed to unmodulated kilohertz fields of higher magnitude [9]. These field strengths must be compared with what neurons require. In rats, a voltage gradient of at least 1 mV mm^−1^ (1 V m^−1^) was needed to affect neuronal spiking [10], and in macaques tES changed when neurons spiked without changing how often they spiked [11].

Biophysical models have begun to explain how neurons respond to TI, and they have refined its premise. A passive membrane cannot extract the envelope by low-pass filtering. Instead, an ion-channel-mediated rectification of membrane current is required, and the same mechanism can block conduction in off-target structures [12]. In point-neuron models, the nonlinearity of ion-channel gating suffices for envelope detection, without the nonlinearity of the Goldman–Hodgkin–Katz current equation [13], and not every neuron type responds to TI [14]. In biophysically realistic models of cortical neurons, TI activated neurons at 75–230 V m^−1^ and produced conduction block above 1700 V m^−1^, strengths that scalp electrodes cannot deliver tolerably [15]. In such models the lowest-threshold elements are the terminals of axon collaterals [16]. This agrees with slice experiments in which direct-current fields polarized the axon terminals of pyramidal neurons in cortical slices two to three times more than their somata [17]. Somata themselves polarize little, by about 0.12 mV per V m^−1^ in hippocampal pyramidal neurons [18]. Layer-5 pyramidal neurons extend their dendrites through all six cortical layers and provide the major output of the cortical column to subcortical targets [19, 20]. Their morphology also makes them sensitive to electric fields: a morphology-based analysis predicted that, of the cortical cell types studied, layer-5 pyramidal somata would be polarized most by subthreshold fields of optimal orientation [21].

Network studies suggest that circuits may matter more than single cells. With a 1 kHz carrier, about 60 V m^−1^, corresponding to about 160 mA at the scalp, was needed to modulate gamma oscillations significantly in rat hippocampal slices, and the selectivity of TI was governed by network adaptation, such as GABA_B_-mediated inhibition, that is faster than the amplitude modulation [9]. In mouse cortical slices, parvalbumin-expressing interneurons were much less likely than pyramidal neurons to respond to TI, and almost all pyramidal neurons stopped responding when isolated from the network, so TI stimulation appears to be largely a network phenomenon [22]. More generally, weak fields with amplitudes typical of endogenous fields entrain and enhance slow oscillations in active neocortical slices [23], entrain the spike phase of neurons in active hippocampal networks at 0.2 V m^−1^ [24], and modulate large-scale cortical activity through network resonance [25].

These studies leave open what TI at field strengths achievable in humans does to cortical neurons and circuits. Neuron-level models have mostly asked when TI makes a quiescent neuron fire, which requires fields of tens to hundreds of volts per meter [15], or have used axon and point-neuron models [12–14]. Network studies have used fields far above those that reach the human brain [9], or slice preparations [22]. It is therefore unknown whether TI at 1 V m^−1^ or less changes the output of an already active, dendritically complex pyramidal neuron over the minutes of a human session, such as the 30 min of striatal TI in the first experiment of Wessel et al [6]. Nor is it known whether a recurrent excitatory–inhibitory network, with or without spike-timing-dependent plasticity (STDP), amplifies such effects. STDP is relevant because the order and interval of pre- and postsynaptic spikes set the sign and size of synaptic change [26–29], and because electrical stimulation shifts spike timing more than spike rate [7, 11]. It is therefore a candidate route by which small timing shifts could accumulate into lasting changes.

We addressed these questions with conductance-based models, which are suited to them for several reasons. The Hodgkin–Huxley formalism describes membrane currents through voltage-gated conductances [30] and remains central to computational neuroscience [31]. In multicompartment models, an extracellular field polarizes the membrane where the field component along a neurite changes: at terminations, bends and branch points [32–34]. Such models expose every voltage, gating variable and spike, allow exact control of the field and permit unlimited repetitions [35, 36].

In this study, we chose to model a thick-tufted layer-5b pyramidal neuron because it is the principal excitatory output neuron of the neocortex. Because the cortex receives the strongest unmodulated carrier during TI [9], cortical layer-5 pyramidal neurons are where off-target effects would arise, and changes in their firing would propagate to subcortical structures. We based the neuron on the model of Hay et al [19], which was fitted by multi-objective optimization to somatic and dendritic recordings from adult rat layer-5b neurons. It reproduces both perisomatic firing and the dendritic Ca^2+^ spikes triggered by coincident back-propagating action potentials and distal input (BAC firing) [19, 37].

Weak fields are thought to act most effectively through active networks [23–25], and interneuron classes respond differently to TI [14, 22]. We therefore chose the network of Vierling-Claassen et al [38], which combines regular-spiking (RS) pyramidal neurons with fast-spiking (FS) and low-threshold-spiking (LTS) interneurons whose inhibition has distinct kinetics. The network was built to explain how optogenetic drive of fast-spiking interneurons enhances gamma rhythms [39]. We added STDP to the network. It has been proposed to underlie the after-effects of alpha-frequency tACS [40], which reflect plasticity rather than entrainment [41]. Direct-current fields of 20 V m^−1^ modulate long-term potentiation and depression in hippocampal slices [42], and daily TI of mouse motor cortex with a 20 Hz beat improved motor skill, possibly through increased expression of synapse-related proteins [43].

Our aim was therefore to determine whether TI at field strengths achievable in humans changes the firing of a validated layer-5 pyramidal neuron model and of a cortical excitatory–inhibitory network. We used a reduced, retuned version of the model of Hay et al [19], with and without a full myelinated axon arbor, and a port of the network of Vierling-Claassen et al [38], with and without STDP. Specifically, we tested whether weak fields change the firing of an already active neuron over 1–30 min, after first establishing what field makes a quiescent neuron fire. A secondary aim was to identify the conductances behind the response. We also asked whether a full axon arbor changes these conclusions. Finally, we asked whether the network amplifies single-cell effects. Because we know of no earlier study of TI in a network with STDP on which to base a specific prediction, the analyses with STDP were exploratory, and we believe this is among the first studies to test TI at 0.1–2 V m^−1^ for up to 30 min of simulated time in both a validated dendritic pyramidal neuron and an excitatory–inhibitory network with STDP, using paired noisy repetitions to bound effect sizes.

## 2. Methods

### 2.1. Overview and software

We simulated two models that share a definition of the TI field and a validation strategy: a single layer-5b pyramidal neuron, with and without an axon arbor (sections 2.3 and 2.4), and a 48-cell cortical network (section 2.5). Single-neuron simulations used a custom fixed-step implicit solver written in Python with Numba [44], which we ran on CPUs and, through numba-CUDA, on GPUs in double precision. We ported the network to Python and NEURON 8.2.7 [45]. For TI runs we wrote a custom double-precision numba-CUDA implementation of the network, because CoreNEURON, NEURON’s GPU engine, cannot apply an extracellular field. Long runs were executed on NVIDIA A100 and H100 GPUs on Indiana University clusters (Big Red 200 and Quartz, respectively), with Python 3.12, NumPy 2.1.3, SciPy 1.16.2, Numba 0.62.1, numba-cuda 0.30.4 and CUDA 12.9. Each cluster package pinned its software versions and froze the model files with a checksum manifest, so that runs on different clusters used identical files. The simulation, analysis and plotting code was written or revised with Claude Code (Claude Opus 5.5, Anthropic) under the authors’ direction, and Claude Code also ran the local simulations and analyses (see the AI disclosure statement). All code is available at https://github.com/vparakka/ti-neuron-network-models (see the data availability statement).

### 2.2. TI electric field

We modeled the TI field as the sum of two collinear, spatially uniform, quasi-static fields:

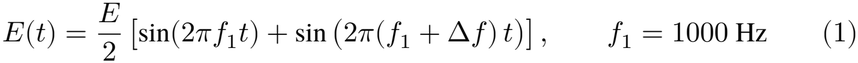

We used a 1 kHz carrier, which preliminary simulations showed to be more effective than the 2 kHz carrier that Grossman et al [2] used in most of their experiments, and beat frequencies Δf from 0 to 150 Hz. At Δf = 0 the two fields form a single 1 kHz field, which we refer to as the carrier alone. Comparing beats with the carrier alone shows whether the envelope adds to the effect of the kilohertz field itself. Throughout, field strength E denotes the peak of the summed field, that is, the maximum of the envelope. Both components had amplitude E/2 and zero phase at field onset, and the field was switched on without a ramp. Each compartment’s extracellular potential was set to the potential of the uniform field at the compartment’s position along the field direction, V_e_ = −E(t)p, where p is the coordinate of the compartment’s center along the field axis. In the neuron, p was measured from the center of the soma, so that positive E points from the soma toward the tuft. In the network, p was the absolute coordinate of each segment’s center, and positive E points from basal to apical dendrites. Membrane current then arises where the field component along the neurite changes, as described by the activating function [32, 33] and by the polarization of terminations and bends [34]. We applied the field either parallel to the neuron’s somatodendritic axis or perpendicular to it, that is, along or across the cell. In the network, we applied the field along +y, the apical axis of the RS cells, with every cell in its original coordinates. Uniform, collinear fields are a simplification, which we return to in the Discussion.

### 2.3. Single-neuron model

We based the neuron on the thick-tufted layer-5b pyramidal neuron model of Hay et al [19] (ModelDB 139653), whose conductance densities were fitted to recordings from adult rats. To capture the cell’s basic morphology without unnecessary detail, we reduced the model to 15 electrical compartments: one somatic, two axon-initial-segment (AIS), five apical-trunk, three tuft and four basal compartments (figure 1(a); table S1). Each compartment was a cylinder; the apical trunk tapered from 5 to 2 µm in diameter, and the total membrane area was 13,234 µm^2^ (table S1). The model retains Hay et al’s ten conductances together with an intracellular Ca^2+^ pool [19]. These are transient and persistent Na^+^ (NaT, NaP), fast non-inactivating K^+^ (Kv3.1), slow- and fast-inactivating K^+^ (Kp, Kt), muscarinic K^+^ (Im), small-conductance Ca^2+^-activated K^+^ (SK), hyperpolarization-activated cation (Ih), and high- and low-voltage-activated Ca^2+^ (CaHVA, CaLVA). CaHVA and CaLVA densities were elevated in a Ca^2+^ hot zone 685–885 µm from the soma [19], measured, as in Hay et al’s code, from the start of the apical trunk and evaluated at each compartment’s center. The most distal trunk compartment and the first compartment of each tuft branch therefore carried the hot-zone densities over their whole length. Channel kinetics were evaluated at 36 °C instead of Hay et al’s 34 °C, with their Q10 of 2.3 from 21 °C applied to the channels they scale (NaT, NaP, Kp, Kt, Im and CaLVA) [19]. The channel equations were Hay et al’s, apart from two numerical safeguards: a series limit at removable singularities, and a lower bound of 1 µs on the time constants of NaT, NaP, CaHVA and CaLVA.

**Figure 1.**
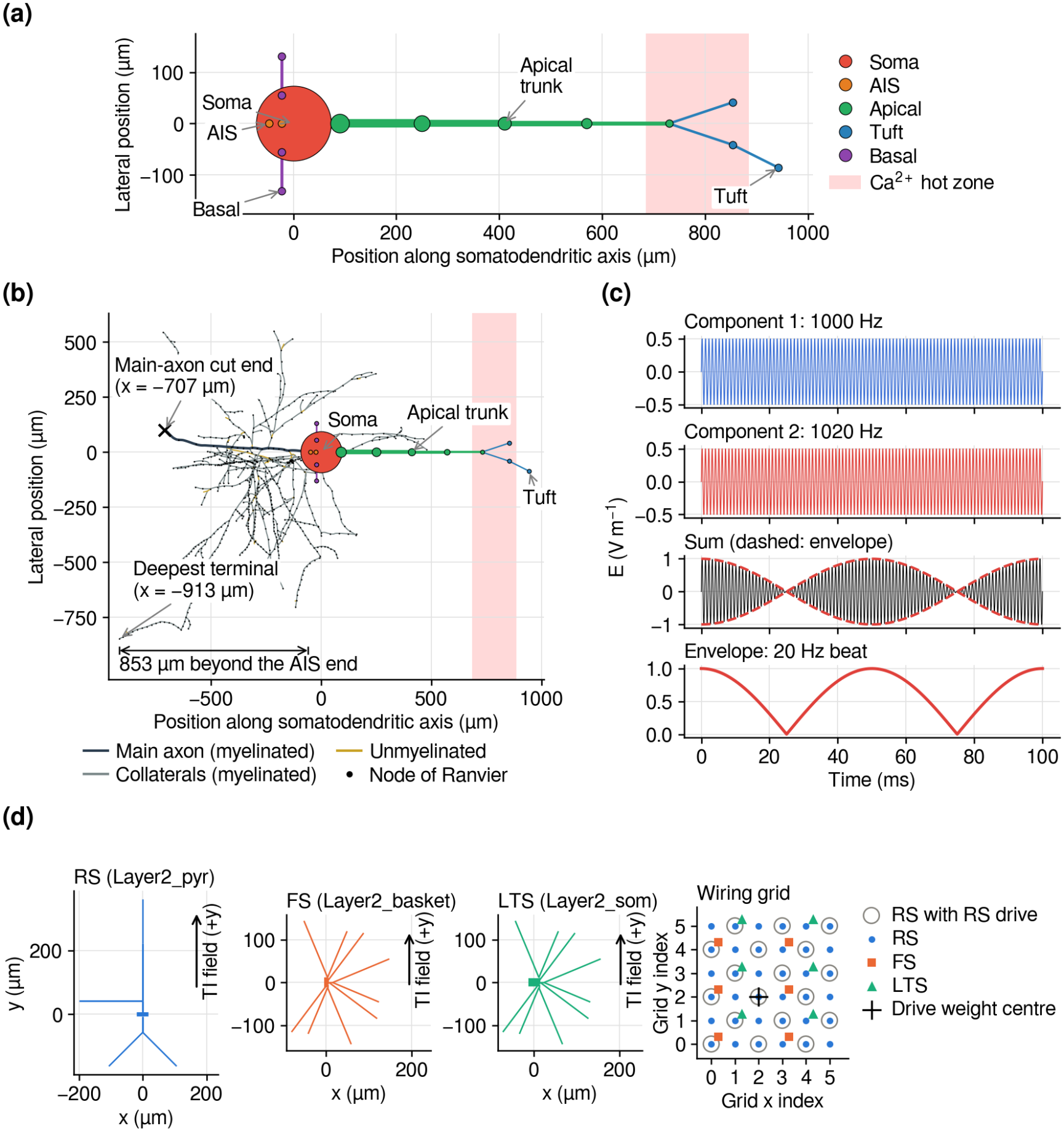
Models and stimulus. (a) The reduced 15-compartment layer-5b pyramidal neuron (soma, two AIS, five apical-trunk, three tuft and four basal compartments), drawn along its somatodendritic axis, with the Ca^2+^ hot zone (685–885 µm) shaded. (b) The attached axon arbor from the Blue Brain model L5_TTPC2_cADpyr232_1 [15, 46–48] (1385 sections, 103 terminals, 670 nodes of Ranvier). (c) TI waveform: fields at 1000 and 1020 Hz sum to a carrier near 1 kHz (1010 Hz) whose envelope beats at 20 Hz; E denotes the envelope peak. (d) The network of 36 RS, 6 FS and 6 LTS cells [38], connected as in table 1, with the field applied along the RS apical axis (+y).

**Table 1.**
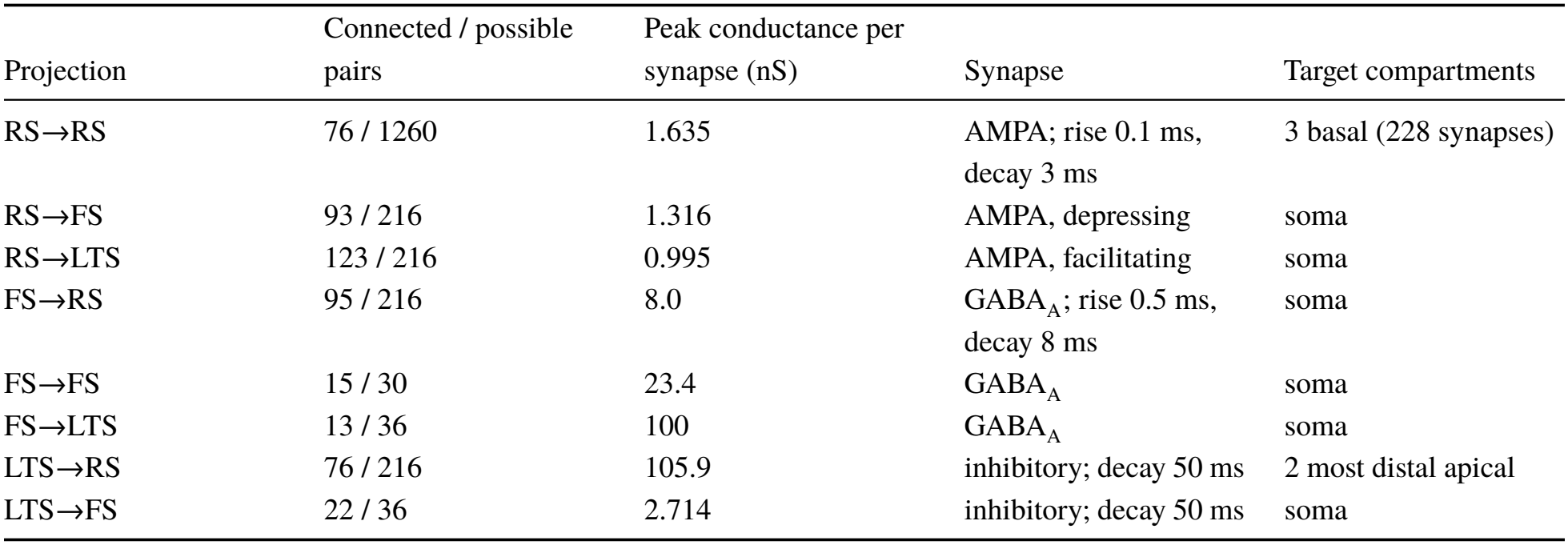
Synaptic connectivity of the network. Connected pairs and peak conductances are from table 3 of Vierling-Claassen et al [38]; there are no LTS→LTS connections (0 of 30 possible). Delays are 1 ms, except RS→RS (1–6 ms with distance).

Because Hay et al’s densities were fitted to the full morphology, 11 of the gated features in their table 1 [19] fell outside the acceptance range in the reduced neuron. We therefore rescaled 18 somatic and apical parameters with a two-stage optimization under three rules: only parameters affecting failing features were changed; every value stayed within Hay et al’s published limits [19]; and values stayed as close as possible to the original ones (table S2). The optimizer was CMA-ES with 24 candidates per generation. Its cost was 100Σe^2^ + Σ(ln f)^2^, where f are the scaling factors and e is the excess of each gated feature: max(0, z − 2.75) for a feature with z-score z against Hay et al’s data, 10 per spike for a wrong spike count, and 20 for a feature that could not be computed. The first stage fitted the BAC-firing features alone (80 generations) and the second all gated features (120 generations), with candidates evaluated at a 10 µs time step. These rules were meant to restore the published behavior while keeping the reduced neuron as close as possible to the validated original. After retuning, all gated features were within range at time steps of 0.0025, 0.005, 0.01 and 0.02 ms, the worst lying 2.63–2.65 standard deviations from the experimental mean. The reduced neuron’s reference current was 0.38 nA, against 0.79 nA in the original model. Some features that were not gated, such as adaptation and the timing of the slow afterhyperpolarization, remained outside their targets.

We detected spikes when the somatic membrane potential crossed −10 mV, with a 2 ms refractory period. We considered a neuron to fire indefinitely when its rate was at least 2 Hz (or 40 Hz for the high-rate baseline) and its complete state, comprising every voltage and gating variable, repeated from spike to spike within a tolerance set by each run’s numerical error. We found thresholds for indefinite firing by bisection to 0.0001 nA. The threshold at ≥2 Hz was 0.1993 nA at every time step from 0.0005 to 0.04 ms (1080 simulations; figure S1(a)), and the f–I relation was monotonic (14.5, 26.4, 38.8, 44.3 and 49.8 Hz at 0.4, 1, 2, 2.5 and 3 nA).

We used two baselines of steady somatic current. At 0.2000 nA, just above threshold, the neuron fired at about 2.2 Hz. At 2.12 nA it fired at 40.1 Hz, the lowest current for indefinite firing at ≥40 Hz being 2.110822 nA (40.0002 Hz). We call these the 2 Hz and 40 Hz neurons. We chose 40 Hz because the rate was high enough that very small changes in firing rate would still show up over the finite simulated time. This rate also matches the RS firing rate used in the network. Before each TI run, we simulated the neuron without a field until its firing settled into a repeating cycle. This took 35–45 s, because the slowest variable, the inactivation gate of NaP, has a time constant of up to 2.2 s. All TI runs started from this burned-in state.

To mimic background synaptic input in the noisy designs, we added temporally correlated noise to the injected current, with a standard deviation of 0.05 nA and a time constant of 3 ms. The noise was an Ornstein–Uhlenbeck process, integrated with the Euler–Maruyama scheme at the simulation time step and started near zero. Each repetition had its own seed, and the field-free settle and the TI run used different seeds. The 2.12 nA current thus remained within about 2.02–2.22 nA 95% of the time.

### 2.4. Axon arbor

Because axon terminals have the lowest thresholds in detailed cortical neuron models [16], we tested whether attaching a full axon arbor to the reduced neuron changes its responses. We took the axon from the Blue Brain model L5_TTPC2_cADpyr232_1 [46–48], the thick-tufted layer-5 cell type used by Wang et al [15]. We built it with the NEURON code of Wang et al, which derives from that of Aberra et al [16] (ModelDB 241165), and ran the code unchanged except for the temperature (36 instead of 37 °C), which then matched that of the reduced neuron. The axon was myelinated according to the rules of Aberra et al [16] with a corrected myelin geometry. Aberra et al’s code gives myelinated sections the outer diameter of the fibre, which then also sets their axial resistance. We restored the inner (axon) diameter and multiplied the capacitance and leak conductance of each myelinated segment by the ratio of its outer to inner surface area, so that each segment kept the total capacitance and leak of its sheath. With Aberra et al’s original geometry, rheobases were within 10% of those reported here. We attached the arbor to the distal end of the reduced neuron’s AIS and rotated it into alignment with the neuron’s axis. The arbor took the place of the Blue Brain cell’s initial segment: its first node was coupled to the distal AIS compartment through the half-segment axial conductance of the NEURON build, and the arbor kept that build’s channel densities, capacitance and leak reversal potentials.

The arbor comprised 1385 sections with 23.3 mm of axon, 103 terminals and 670 nodes of Ranvier, and it extended 853 µm beyond the end of the AIS along the neuron’s axis (figure 1(b)). The main axon ended where the original reconstruction had been cut, 707 µm along the axis, and we kept this cut end active: its channels were unchanged and, as at every terminal, no axial current left the end (sealed end). The arbor roughly doubled the neuron’s rheobase, defined as the smallest 1 s current step that evoked a spike (NEURON, 36 °C), from 0.0344 to 0.0727 nA. We therefore re-determined the 40 Hz baseline with the arbor as the smallest current, in 0.01 nA steps, that settled at ≥40 Hz: 2.09 nA (40.12 Hz), against 2.12 nA (40.10 Hz) without the arbor.

Our solver reproduced NEURON’s somatic spike counts in all 30 test runs with and without the arbor. Its GPU version matched NEURON in 42 reference runs, covering this neuron and versions of the network’s cell types fitted with axons (see the Discussion), under step currents and strong fields, with identical somatic spike times and identical spike counts at every axonal monitor. As a yardstick for the effect of an axon on TI thresholds, we also simulated two intact Blue Brain cells from Wang et al [15] (the L5 TTPC2 and an L2/3 pyramidal cell, clone 1), each with its full myelinated axon, with the published model’s two 30 µm axon stub sections, or without an axon.

### 2.5. Network model

The network of Vierling-Claassen et al [38] (ModelDB 141273) represents primary somatosensory cortex with 36 RS pyramidal neurons and 6 FS and 6 LTS interneurons. Pyramidal neurons have eight compartments, and all cells are multicompartment models with active somatic and dendritic currents of Hodgkin–Huxley type [38]. We ported the network to Python and NEURON 8.2.7 [45], loading the authors’ cell templates and channel files unchanged. We re-implemented its optogenetic drive, background noise and model local field potential (LFP) so that the port could be validated against the original simulations.

Connectivity follows table 1. Connections were drawn once at random at experimentally based rates and then held fixed [38]. Synapses were activated when the presynaptic soma crossed 0 mV [38]. Excitatory (AMPA) synapses had rise and decay time constants of 0.1 and 3 ms, FS synapses (GABA_A_) 0.5 and 8 ms, and LTS synapses a decay time constant of 50 ms [38]. Excitatory synapses onto FS cells depressed, and those onto LTS cells facilitated [38]. Synaptic delays were 1 ms, except between RS cells, where they ranged from 1 to 6 ms with distance [38]. RS→RS synapses contacted three basal compartments of the target cell (228 synapses for 76 connections), LTS→RS synapses the two most distal apical compartments, and all other synapses the soma. The peak conductance was the same at every targeted compartment [38].

At the published temperature of 30 °C, the model LFP of our port was identical to that of the authors’ code (maximum difference 0 mV over 24,001 samples), and our runs reproduced the authors’ archived runs bit for bit. The frequencies of peak power in the four network simulations of the original paper were reproduced (32, 8 and 24 Hz, and 48 Hz where the paper reports a high-pass response), as was the background RS rate (9.19 versus 9.2 Hz) [38]. We ran all TI simulations at 36 °C to match the single-neuron kinetics. At 36 °C the corresponding peak frequencies were 32, 8 and 16 Hz (80 Hz for the high-pass simulation), and the background RS rate was 7.86 Hz. After this change, the 30 °C option still reproduced the archived run exactly (49 of 49 spikes in the first 50 ms; LFP identical at all 2001 samples). The GPU implementation produced the same spike times as NEURON at every validation point, except that at two strongly chaotic points the two codes diverged 117 and 288 ms after field onset, because rounding differences were amplified.

Every cell received independent current noise with a standard deviation of 0.05 nA and a time constant of 3 ms, generated as for the single neuron, with one random stream per cell. In runs without STDP, each RS cell also received 1.15515 nA, at which the mean RS rate was 40.017 Hz with a 1 µs time step. This was the smallest current for which the whole-cycle rate over the last 5 s of a 20.5 s run reached 40 Hz, the rate of the 40 Hz neuron. Interneurons received noise only, and the FS cells did not fire. Because FS cells were silent with noise alone, runs with STDP also gave current to the FS cells: each RS cell received 1.168 nA and each FS cell 0.261 nA, while LTS cells received noise only. This pair kept the network in a regime in which LTS cells fire and FS cells fire sparsely (section 3.7) and, within that regime, maximized the rates of all three populations. FS rates near 10 Hz together with LTS rates of 2–5 Hz could not be reached with a common FS current. After burn-in, the mean rates were 40.6 Hz (RS), 1.8 Hz (FS, with one cell at 10.4 Hz) and 44.9 Hz (LTS), measured over the last 5 s of a 20.5 s burn-in.

### 2.6. Spike-timing-dependent plasticity

In plastic runs, all 228 RS→RS synapses followed a classic pair-based additive rule [49, 50]:

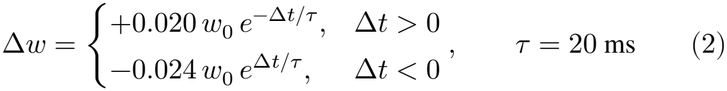

Here Δt = t_post − t_pre and w_0_ is the initial weight; weights were capped at 2w_0_. We took the rule from our earlier, unpublished network model and scaled it to these synapses. Plasticity was active only during TI, after burn-in, and we logged the mean RS→RS weight every second. Weights could not fall below 0. Each synapse kept a presynaptic trace and each RS cell a postsynaptic trace; each trace rose by 1 at an event and decayed with time constant τ, so that all spike pairs contributed. Depression was applied when a presynaptic event arrived, and potentiation at each postsynaptic spike. The weight w was the peak conductance of the synapse, a double-exponential AMPA conductance with time constants of 0.1 and 3 ms.

### 2.7. Numerical methods and verification

We integrated the single neuron with a 5 µs time step, updating gating variables by the exponential (Rush–Larsen) rule [51], membrane potentials by the backward Euler method with a Hines tree solve, and the Ca^2+^ concentration by the forward Euler method. Because strong kilohertz fields are where a coarse step fails, every run included a field-on time-step check. The check compared spike counts at 28 test points between the working step and a 0.25 µs reference. Protocol A comprised 16 strong-field points without injected current (323–800 V m^−1^), and protocol B 12 points with the baseline current (2–375.8 V m^−1^). A point passed if the two counts agreed within the largest of three tolerances: the change in the reference count when TI onset was shifted slightly, one spike, or 10% of the reference count. A 5 µs step passed all 28 points, whereas 10 and 20 µs steps failed (figure S1(a)). Every run also included a control in which the Na^+^ conductances were removed and the detector had to count zero spikes under strong fields. This control excludes detector artifacts. On the cluster, the first minute of every deterministic simulation reproduced the corresponding laboratory run to within 1 µs.

We integrated the network with a 1 µs step. For the network, we adapted protocol A: 16 strong-field points without injected current, reaching 1703 V m^−1^, applied to the three isolated cell types and to the network without noise. The points kept the single neuron’s offsets from each model’s own threshold: 687.8, 930.5, 1082.3, 1258.8 and 1703 V m^−1^ for the RS and FS cells and the network, and 508.4, 687.8, 800, 930.5 and 1258.8 V m^−1^ for the LTS cell, each at beats of 0, 20 and 150 Hz along +y, plus the highest field at 20 Hz along +x. Noise was omitted because it is redrawn at every step and so would itself change with the step. We tested 23 time steps from 0.03125 µs to 0.1 ms, with the finest as reference. The isolated RS cell passed all 16 points at steps of 5 µs or less, whereas the FS cell failed one point (1703 V m^−1^) at every step, and the result for the full network varied with the step (figure S1(b)). We did not run protocol B for the network, a limitation we return to in the Discussion.

### 2.8. Simulation protocols

Table 2 lists all protocols. For the single neuron, we first asked what field makes a quiescent neuron fire (A1). We applied 1 min of TI without injected current, over a grid of beat frequencies (0–150 Hz) and field strengths up to 800 V m^−1^, parallel and perpendicular to the neuron, at 12 beat frequencies (0, 5, 10, 20, 30, 40, 50, 60, 80, 100, 120 and 150 Hz) and 30 field strengths spaced logarithmically from 10 to 800 V m^−1^. The activation threshold was the weakest field on the grid that drove the neuron above 1 Hz over 1 min. We then applied weak fields to firing neurons (A2, A3): 1 min of TI at the 0.2000 and 2.12 nA baselines, without noise at 0–10 V m^−1^ and with noise at 0–2 V m^−1^ (100 repetitions per point). For the 40 Hz neuron we also ran the noisy design over 5 and 30 min. The noise-free grids used the 12 beats of A1 and fields of 0–2 V m^−1^ in 0.1 V m^−1^ steps and 2.5–10 V m^−1^ in 0.5 V m^−1^ steps, together with the 30 fields of A1. The noisy grids used 21 fields of 0–2 V m^−1^ in 0.1 V m^−1^ steps and 12 beats of 0, 10, 20, 30, 40, 50, 60, 80, 100, 120, 140 and 160 Hz.

**Table 2.**
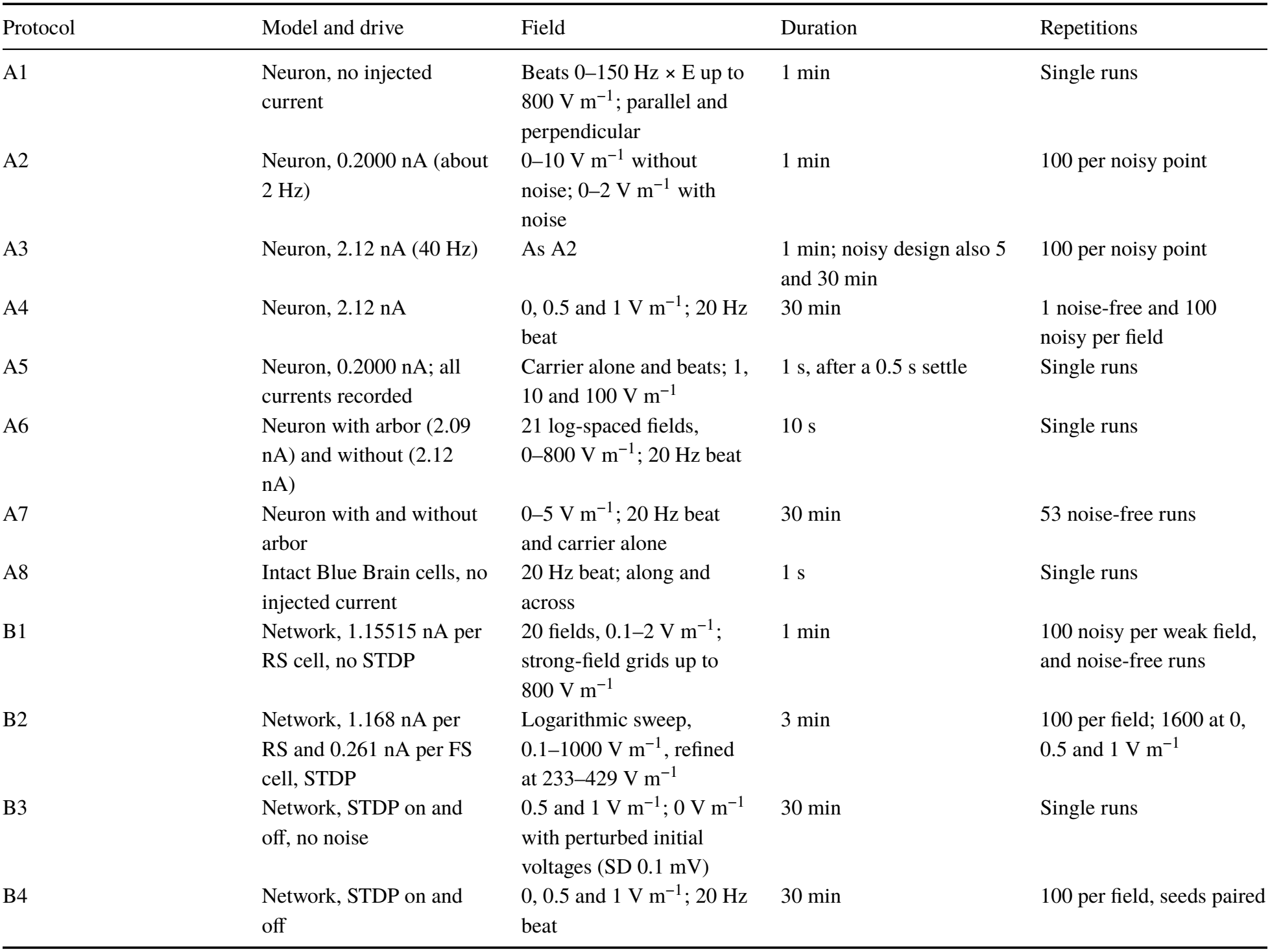
Simulation protocols. Fields are parallel to the somatodendritic (RS apical) axis unless stated.

| Protocol | Model and drive | Field | Duration | Repetitions |
|---|---|---|---|---|
| A1 | Neuron, no injected current | Beats 0–150 Hz × E up to 800 V m<sup>−1</sup>; parallel and perpendicular | 1 min | Single runs |
| A2 | Neuron, 0.2000 nA (about 2 Hz) | 0–10 V m<sup>−1</sup> without noise; 0–2 V m<sup>−1</sup> with noise | 1 min | 100 per noisy point |
| A3 | Neuron, 2.12 nA (40 Hz) | As A2 | 1 min; noisy design also 5 and 30 min | 100 per noisy point |
| A4 | Neuron, 2.12 nA | 0, 0.5 and 1 V m<sup>−1</sup>; 20 Hz beat | 30 min | 1 noise-free and 100 noisy per field |
| A5 | Neuron, 0.2000 nA; all currents recorded | Carrier alone and beats; 1, 10 and 100 V m<sup>−1</sup> | 1 s, after a 0.5 s settle | Single runs |
| A6 | Neuron with arbor (2.09 nA) and without (2.12 nA) | 21 log-spaced fields, 0–800 V m<sup>−1</sup>; 20 Hz beat | 10 s | Single runs |
| A7 | Neuron with and without arbor | 0–5 V m<sup>−1</sup>; 20 Hz beat and carrier alone | 30 min | 53 noise-free runs |
| A8 | Intact Blue Brain cells, no injected current | 20 Hz beat; along and across | 1 s | Single runs |
| B1 | Network, 1.15515 nA per RS cell, no STDP | 20 fields, 0.1–2 V m<sup>−1</sup>; strong-field grids up to 800 V m<sup>−1</sup> | 1 min | 100 noisy per weak field, and noise-free runs |
| B2 | Network, 1.168 nA per RS and 0.261 nA per FS cell, STDP | Logarithmic sweep, 0.1–1000 V m<sup>−1</sup>, refined at 233–429 V m<sup>−1</sup> | 3 min | 100 per field; 1600 at 0, 0.5 and 1 V m<sup>−1</sup> |
| B3 | Network, STDP on and off, no noise | 0.5 and 1 V m<sup>−1</sup>; 0 V m<sup>−1</sup> with perturbed initial voltages (SD 0.1 mV) | 30 min | Single runs |
| B4 | Network, STDP on and off | 0, 0.5 and 1 V m<sup>−1</sup>; 20 Hz beat | 30 min | 100 per field, seeds paired |

A 30 min test (A4) asked whether a weak-field effect accumulates over a session. The 40 Hz neuron received 30 min of TI with a 20 Hz beat at 0, 0.5 and 1 V m^−1^, with one noise-free run and 100 noisy repetitions per field. We chose the 20 Hz beat following Grossman et al [2], whose field-steering simulations and phantom tests used 1 and 1.02 kHz currents, and Modak et al [52], who applied TI with a 20 Hz beat in humans. To identify the mechanism (A5), we recorded the somatic and AIS membrane potentials, every conductance’s current, the intracellular Ca^2+^ concentration and the SK gate. These runs used the 0.2000 nA baseline, the carrier alone and beats, at 1, 10 and 100 V m^−1^, with beats of 5, 10, 20 and 30 Hz. Each run had 1 s of TI after a 0.5 s field-free settle from the burned-in state, sampled every 20 µs. Changes in current were averaged over all samples with a somatic potential below −40 mV and taken relative to the run without a field.

With the axon arbor, we repeated two tests. The first (A6) was a 10 s strong-field scan from the burned-in 40 Hz state, with a 20 Hz beat at 21 log-spaced field strengths from 0 to 800 V m^−1^. The second (A7) was the 30 min weak-field run without noise at 0–5 V m^−1^, with the 20 Hz beat and with the carrier alone (53 runs; 28.7 GPU h on an H100). All 13 automated checks of A7 passed, and its first 10 s matched the laboratory CPU runs spike for spike. In the yardstick simulations (A8), each intact cell received 1 s of TI with a 20 Hz beat and no injected current, with the field along or across the cell. Its threshold was the weakest field on the grid that evoked at least one spike.

In the network, runs without plasticity (B1) asked whether weak fields change population rates within 1 min. They applied 1 min of TI with a 20 Hz beat at 20 field strengths from 0.1 to 2 V m^−1^ (100 noisy repetitions each, plus single noise-free runs). They also applied strong-field grids up to 800 V m^−1^ in both orientations, with and without the 40 Hz current (2226 simulations in total; 60.2 H100 GPU h). With plasticity and FS drive (B2), the network received 3 min of TI without a field and at 13 log-spaced fields from 0.1 to 1000 V m^−1^ (0.1, 0.2, 0.5, 1, 2, 5 V m^−1^ and so on), with 100 noisy repetitions per field. The sweep was then refined automatically: where a population’s mean rate first differed from its rate without a field by more than 1 Hz, five log-spaced fields were added between that field and the next weaker one. All three populations first met this criterion at 500 V m^−1^ (RS +1.91 Hz, FS +1.87 Hz and LTS +12.84 Hz, against at most +0.67 Hz at 200 V m^−1^), so fields at 233, 271, 316, 368 and 429 V m^−1^ were added. A follow-up added 1500 repetitions at 0, 0.5 and 1 V m^−1^ (1600 in total) to resolve an apparent rise in RS rates at these fields (section 3.8).

To assess chaos (B3), we ran the network without noise for 30 min at 0.5 and 1 V m^−1^, and once at 0 V m^−1^ after randomly perturbing every initial membrane potential (standard deviation 0.1 mV), with plasticity on and off. In the 30 min network test (B4), the network received 30 min of TI with a 20 Hz beat at 0, 0.5 and 1 V m^−1^. Each field was repeated 100 times with noise, using identical random seeds with plasticity on and off (about 540–560 H100 GPU h). Section 3.9 explains why this test relied on noisy repetitions rather than single runs.

### 2.9. Outcome measures and statistics

We measured the change in mean firing rate from the 0 V m^−1^ condition for each population and the change in spike count per cell over 30 min. Because whole spikes are a coarse measure, we also computed the fractional spike loss for noise-free 30 min runs: the cumulative delay of spike times relative to the no-field run, divided by the interspike interval. We quantified phase locking of spikes to the beat by the phase-locking value, PLV = |N^−1^ Σ_k_ exp(iφ_k_)|, where φ_k_ is the phase of the envelope at spike k. PLV was set to zero when fewer than three spikes occurred. The phase of spike k was φ_k_ = 2πΔf t_k_ (mod 2π), with t_k_ measured from field onset, so that phase zero is the envelope maximum. In the single neuron, spikes in the first 0.1 s were excluded; for the network, PLV was computed from the pooled spikes of each population. For the network we also recorded the mean RS→RS weight change.

For noisy designs we report means with 95% confidence intervals and correct for multiple comparisons with the Holm procedure [53]. We tested effects of beat frequency with one-way ANOVA, dependence on field strength with the slope of rate against field, and robustness with a rank test. We computed minimum detectable effects for 80% power, so that null results could be read as bounds on effect size. Random seeds were identical between conditions with and without plasticity, allowing paired comparisons. For the network, each field was compared with 0 V m^−1^ by Welch’s t test on the repetitions’ mean rates or spike counts, with Welch 95% confidence intervals (Welch–Satterthwaite degrees of freedom) and the Mann–Whitney U test as the rank test. The slope was a linear regression of the repetitions’ rates on field strength. The minimum detectable effect was (t_0_._975_ + t_0_._80_)·SE with the same degrees of freedom. For the single neuron’s noisy grids, a one-way ANOVA across beats compared the rate changes at all non-zero fields, followed by Bonferroni-corrected t tests when it was significant. Phase locking was tested with the Rayleigh test.

## 3. Results

### 3.1. Both models reproduced their reference data

Before applying any field, we checked that both models reproduced their reference data. After retuning, the reduced pyramidal neuron reproduced all gated experimental features of Hay et al [19], the worst lying 2.63–2.65 standard deviations from the experimental mean (section 2.3). With Na^+^ conductances removed, the detector counted no spikes under strong fields, and a 5 µs time step passed all 28 points of the time-step check (section 2.7). The network port reproduced the original simulations at 30 °C: the frequencies of peak power matched those of the published network figures, and the background RS rate was 9.19 Hz against the published 9.2 Hz [38] (section 2.5; figure S2). Figure 1 summarizes both models and the TI waveform.

### 3.2. TI fired a quiescent neuron only above 200 V m^−1^

Without injected current, TI made the neuron fire only at strong fields along its somatodendritic axis (figure 2). With a 20 Hz beat, a 100 V m^−1^ field produced a kilohertz ripple whose amplitude followed the beat, but no spikes. At 214 V m^−1^ the neuron did not fire, at 215 V m^−1^ it fired once near a beat peak, and at 600 V m^−1^ it fired 19 spikes in 0.2 s, bunched on the beat peaks every 50 ms (figure 2(a)). Over 1 min, the activation threshold on the field grid was 205.3 V m^−1^ for beats of 0 and 5 Hz and 238.8 V m^−1^ for beats of 10–150 Hz (figure 2(c)). A 1 kHz field without an envelope was therefore suprathreshold at these strengths. At 800 V m^−1^ the neuron fired at 37.5–57.2 Hz. With the field across the neuron (i.e. perpendicular to the apical dendrite), no spikes occurred up to 800 V m^−1^, the top of the range tested (figure 2(b)). Above threshold, spikes were locked to the beat (PLV 0.70–1.00; figure 2(d)).

**Figure 2.**
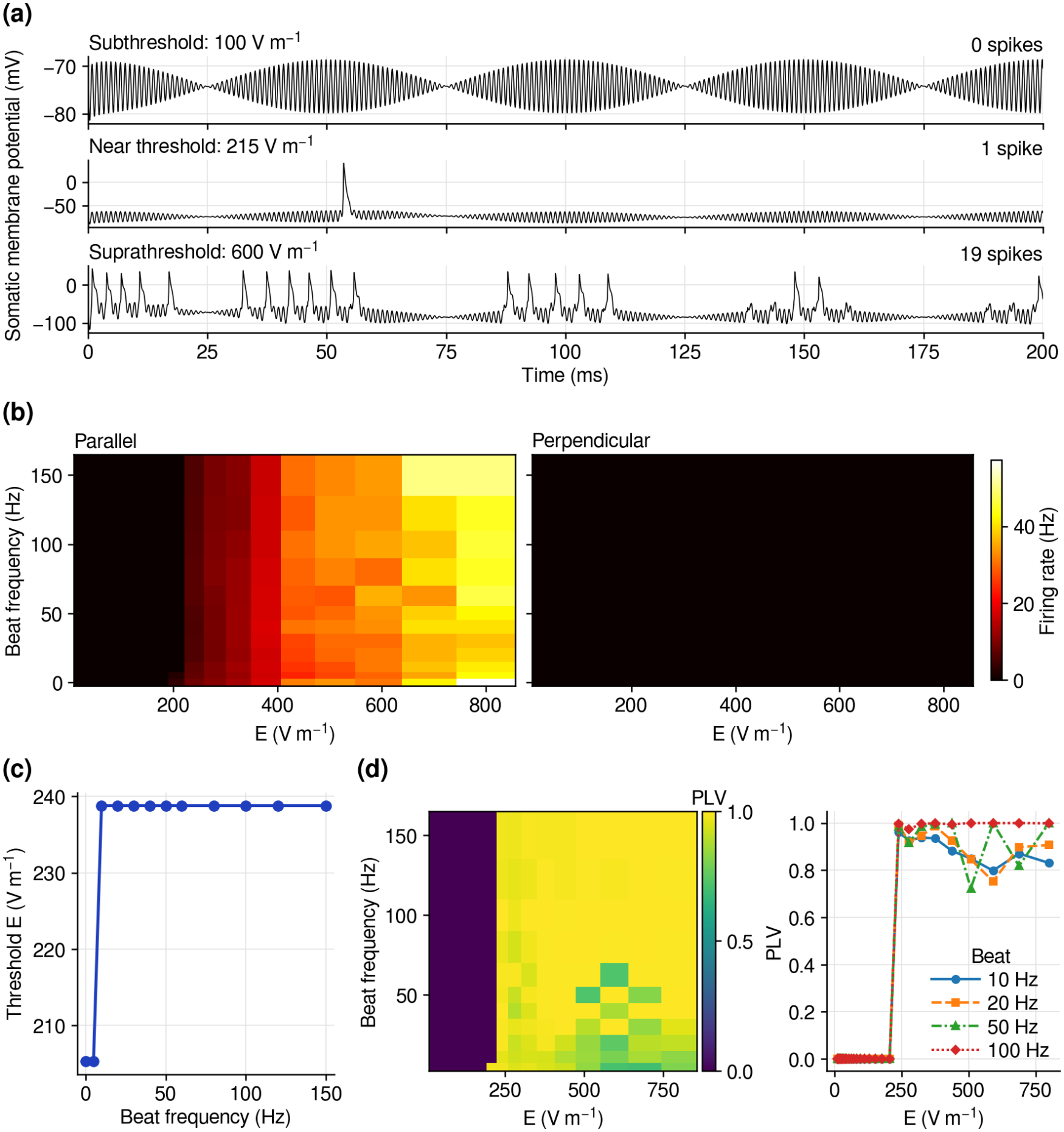
Strong fields on a quiescent neuron (no injected current, parallel field unless stated). (a) Somatic membrane potential during 0.2 s of TI with a 20 Hz beat at 100, 215 and 600 V m^−1^. (b) Firing rate over 1 min against beat frequency and field strength, for parallel (left) and perpendicular (right) fields; the perpendicular map is zero everywhere. (c) Activation threshold, the first field giving a rate above 1 Hz, against beat frequency. (d) Phase-locking value of spikes to the beat, set to zero where fewer than three spikes occurred.

These thresholds lie at the upper end of, or just above, those of realistic cortical neuron models of TI (75–230 V m^−1^) [15], and they overlap the peak fields of electroconvulsive therapy in the brain, 2.1–2.5 V cm^−1^ [54]. They are, however, about 260–300 times the cortical field of 2 mA tES [1].

### 3.3. Weak fields barely changed the firing of an active neuron

Weak fields had minute effects on a neuron that was already firing (figure 3). At 0.2000 nA (2.15 Hz without a field), 1 min of TI without noise changed nothing between 0 and 3 V m^−1^. From 3.5 V m^−1^ with the carrier alone, and from 4.5 V m^−1^ with beats, the rate rose in steps of one spike per minute (0.017 Hz), reaching at most +0.15 Hz (carrier) and +0.067 Hz (beats) at 10 V m^−1^ (figure 3(a)). With noise, the mean changes at 0–2 V m^−1^ lay between −0.017 and +0.020 Hz and did not depend on beat frequency (one-way ANOVA, F = 0.95, p = 0.49). For comparison, 508 V m^−1^ raised the rate by 27–38 Hz.

**Figure 3.**
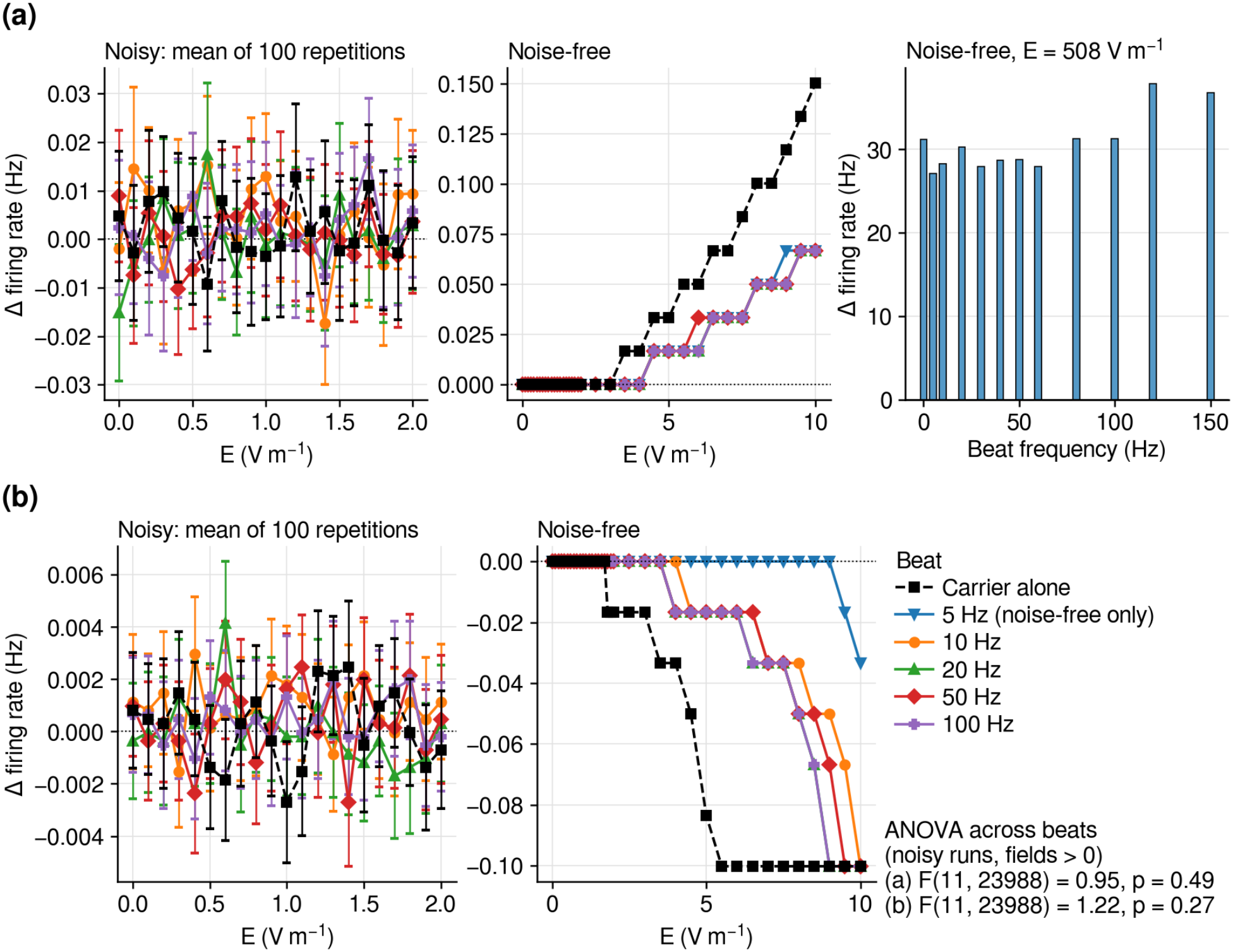
Weak fields on firing neurons. (a) Change in firing rate during 1 min of TI for the neuron firing at about 2 Hz (0.2000 nA). Left, means of 100 noisy repetitions at 0–2 V m^−1^ with 95% confidence intervals; center, noise-free runs at 0–10 V m^−1^; in both, one line per beat frequency, with the carrier alone dashed. Right, the change at 508 V m^−1^ for each beat frequency, for comparison. (b) As the left and center plots of (a), for the neuron firing at 40 Hz (2.12 nA).

At 2.12 nA (40.1 Hz), weak fields instead slowed the neuron, again in steps of one spike per minute (−0.0167 Hz). The first step appeared below 2 V m^−1^ with the carrier alone and between about 4 and 10 V m^−1^ with beats, and most conditions reached −0.1 Hz (six spikes per minute) at 10 V m^−1^ (figure 3(b)). With noise, all changes at 0–2 V m^−1^ stayed within a few thousandths of a hertz of zero, without an effect of beat frequency (p = 0.27 over 1 min, and 0.64 and 0.59 over 5 and 30 min). Perhaps surprisingly, in the noise-free runs the carrier alone changed the firing rate at weaker fields than any nonzero beat frequency did, although these changes remained small in absolute terms.

We next asked whether such a small effect accumulates over a session. Over 30 min with a 20 Hz beat (table 3), the noise-free neuron fired 72,183 spikes without a field, 72,183 at 0.5 V m^−1^ and 72,182 at 1 V m^−1^. One spike fewer in half an hour corresponds to about 0.0006 Hz. With noise, the mean changes were −0.39 spikes at 0.5 V m^−1^ and −0.30 spikes at 1 V m^−1^, and all 95% confidence intervals lay within −1.31 to +0.65 spikes, so effects larger than one to two spikes in 30 min are excluded. Without noise, the spike train stayed within 1 ms of the no-field train for 94–380 s.

**Table 3.** Thirty-minute weak-field results (20 Hz beat, parallel field). For noisy designs, values are mean changes from 0 V m^−1^.

| Model | Noise | 0 V m<sup>−1</sup> | 0.5 V m<sup>−1</sup> | 1 V m<sup>−1</sup> | Comment |
|---|---|---|---|---|---|
| Neuron without arbor (2.12 nA) | None | 72,183 spikes | 72,183 spikes | 72,182 spikes | 0.75 spike lost at 1 V m<sup>−1</sup> (spike timing) |
| Neuron with arbor (2.09 nA) | None | 72,207 spikes | 72,207 spikes | 72,206 spikes | 0.53 spike lost at 1 V m<sup>−1</sup>; slowing 0.70 times that without arbor |
| Neuron without arbor | 100 noisy repetitions | Reference | −0.39 spikes | −0.30 spikes | 95% CIs within −1.31 to +0.65 spikes |
| Network RS cells, STDP off | 100 noisy repetitions | Reference | +2.21 spikes per cell | −0.11 spikes per cell | 95% CIs within −2.51 to +4.57; detectable change 3.4 spikes |
| Network RS cells, STDP on | 100 noisy repetitions | Reference | Not significant | Not significant | Spread 97 times larger; detectable change about 356 spikes |

### 3.4. Potassium currents opposed firing, and slow Ca^2+^ clearance blocked envelope effects

To find out why these effects were so small, we recorded every conductance (figure 4). With the carrier alone at 0.2000 nA, the 1 kHz ripple at the soma grew in proportion to the field: about 56 µV at 1 V m^−1^, 0.56 mV at 10 V m^−1^ and 5.6 mV at 100 V m^−1^. The AIS experienced about 1.75 times more, roughly 100 µV, 1 mV and 9.7 mV (figure 4(a)). Averaged between spikes, the field added mostly outward current (figure 4(b)). At 1 V m^−1^ every change was below 0.01 µA cm^−2^. At 10 V m^−1^, Kv3.1 added about 0.5 µA cm^−2^ of outward current, against 0.1 µA cm^−2^ or less of inward current through each Na^+^ conductance. At 100 V m^−1^, Kv3.1 added 4.8 and SK 4.5 µA cm^−2^ of outward current, while each Na^+^ current changed by less than 0.05 µA cm^−2^. Between spikes, the field therefore tended to stabilize the membrane. These mean currents do not by themselves explain why this neuron fired slightly faster above 3.5 V m^−1^ (section 3.3), a point we return to in the Discussion.

**Figure 4.**
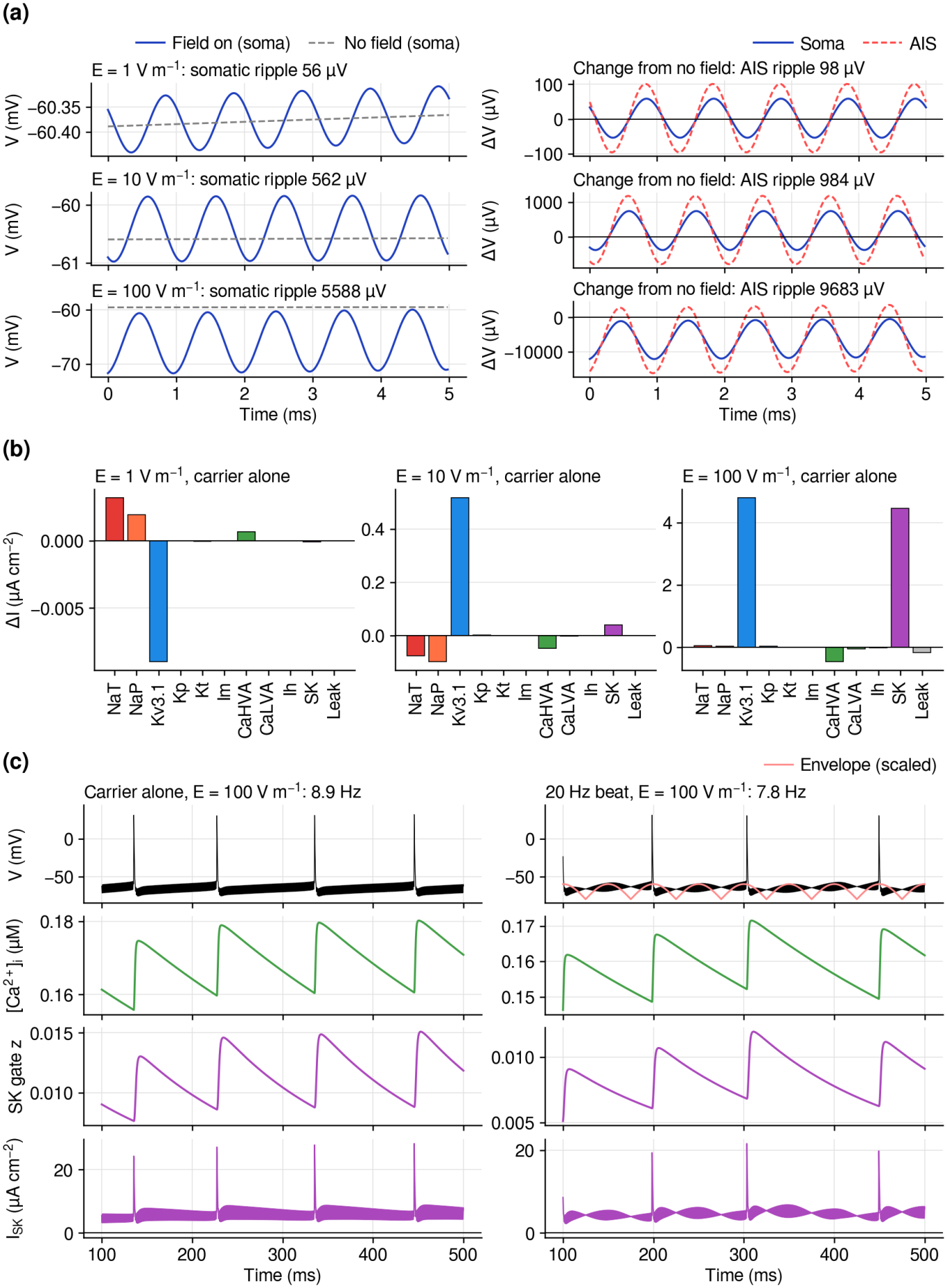
Why weak-field effects are small (0.2000 nA). (a) The 1 kHz ripple between spikes, carrier alone, over 5 ms at 1, 10 and 100 V m^−1^ (top to bottom). Left, somatic membrane potential, with the no-field trace dashed and the somatic ripple amplitude above each plot. Right, the change from the no-field trace at the soma and AIS, with the AIS ripple amplitude above each plot. (b) Mean change in each conductance’s current between spikes at the soma at 1, 10 and 100 V m^−1^, carrier alone; positive values are outward. (c) Membrane potential, intracellular Ca^2+^, SK gate and SK current at 100 V m^−1^, with the carrier alone and with a 20 Hz beat.

The troughs of the envelope did not release this potassium brake (figure 4(c)). SK is gated by intracellular Ca^2+^, which cleared with a time constant of 369 ms, much longer than the 10–100 ms troughs of the beat. Ca^2+^ therefore stayed elevated, and SK remained open, through the troughs. At 100 V m^−1^ the 20 Hz beat drove the neuron slightly less than the carrier alone (7.8 versus 8.9 Hz). At 10 V m^−1^ the carrier alone added one spike within the analysis window (3.3 versus 2.2 Hz), whereas beats of 5–30 Hz did not, and TI never produced more firing than the carrier alone.

### 3.5. A full axon arbor reinforced the results obtained without it

Our thresholds without an axon (205–239 V m^−1^) lay at the upper end of, or just above, the range of full-morphology models (75–230 V m^−1^) [15]. We therefore asked whether a full axon arbor changes our results. Adding the arbor made the neuron more sensitive to strong fields but reduced the effect of weak fields (figure 5). In the 10 s strong-field scan at 40 Hz, the neurons with and without the arbor fired at the same rate, 40.0–40.1 Hz, up to 45.3 V m^−1^ (figure 5(b)). Between 61.3 and 112.2 V m^−1^ the neuron with the arbor responded first: at 82.9 V m^−1^ its somatic rate fell to 34.1 Hz, while the neuron without the arbor still fired at 39.6 Hz. From 151.8 V m^−1^ the axon fired more often than the soma. At that field the end of the AIS fired at 80.1 Hz and the soma at 61.4 Hz, against 36.8 Hz without the arbor. At 800 V m^−1^ the corresponding rates were 218, 120.5 and 91.7 Hz, and the cut end of the main axon fired at 380 Hz.

**Figure 5.**
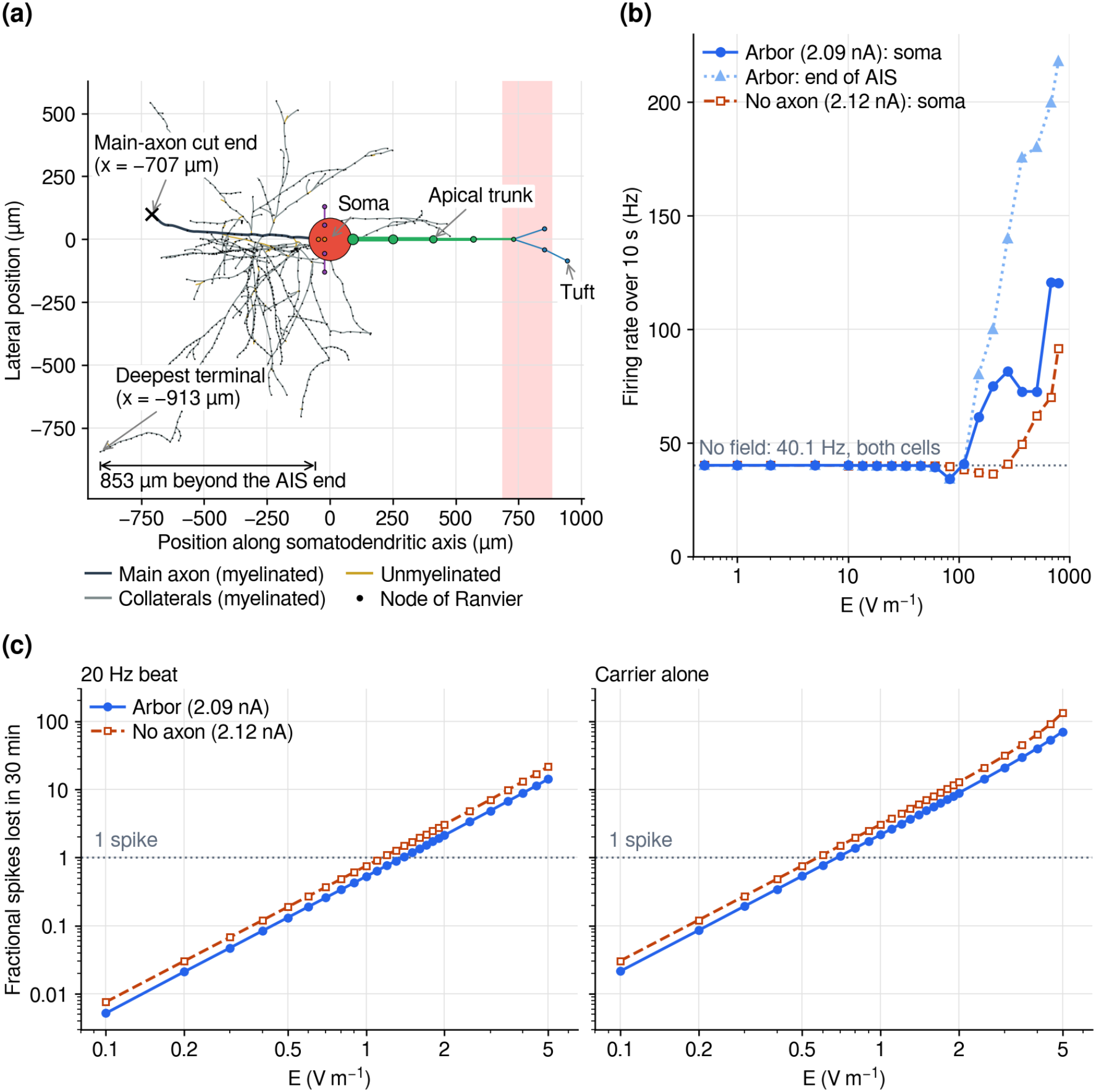
Effect of a full axon arbor. (a) The reduced neuron with its arbor along the somatodendritic axis: main axon dark, myelinated collaterals gray, unmyelinated segments yellow, nodes of Ranvier black. (b) Firing rate during 10 s of TI at 40 Hz with a 20 Hz beat, at 21 field strengths from 0 to 800 V m^−1^: soma with the arbor, end of the AIS with the arbor, and soma without the arbor. (c) Fractional spikes lost over 30 min against field strength (0.1–5 V m^−1^), with and without the arbor, for the 20 Hz beat and the carrier alone; both axes logarithmic.

The yardstick simulations put these numbers in context (table S3). In intact Blue Brain cells, the full axon lowered TI thresholds by a factor of 11 to 21. For the L5 TTPC2 cell with the field along its axis, the threshold fell from 1258.8 V m^−1^ without an axon to 61.3 V m^−1^ with it, whereas the published two-section stub lowered it only to 437.1 V m^−1^. A layer-5 pyramidal neuron with an axon therefore responds from about 60 V m^−1^, consistent with realistic neuron models [15], but this is still about 77 times the 0.8 V m^−1^ that reaches human cortex with 2 mA tES [1].

At weak fields, the arbor left the 30 min result unchanged (figure 5(c); table 3). With a 20 Hz beat, the neuron with the arbor fired 72,207 spikes without a field, 72,207 at 0.5 V m^−1^ and 72,206 at 1 V m^−1^, against 72,183, 72,183 and 72,182 spikes without an arbor. Because whole spikes are a coarse measure, we also computed the fractional spike loss (section 2.9). At 1 V m^−1^ with the 20 Hz beat, the neuron with the arbor lost 0.53 spike and the neuron without it 0.75. Between 0.1 and 1 V m^−1^, the slowing with the arbor was 0.700–0.709 times that without it, for both the beat and the carrier alone. At 5 V m^−1^ the ratio was 0.66 with the beat and 0.53 with the carrier alone.

In both neurons the slowing grew with the square of the field below 1 V m^−1^, and the delay accumulated linearly over 30 min, indicating a steady slowing rather than a transient. With the carrier alone at 1 V m^−1^, the neurons lost two (arbor) and three (no arbor) whole spikes. The one-spike drop with the arbor at 1 V m^−1^ reflects the cut-off: the last spike missed the end of the 30 min window by 30 µs. The arbor thus makes the neuron responsive to strong fields from about 60 V m^−1^, as expected from the biophysics of axon terminals [16], but it reduces rather than amplifies the effect of weak fields.

### 3.6. Without plasticity, the network did not respond to weak fields

In the network without STDP, 1 min of TI at 0.1–2 V m^−1^ changed no population’s firing rate (figure 6), so the network did not detectably amplify the small single-cell effects. None of the 20 field strengths differed from 0 V m^−1^ after Holm correction (100 noisy repetitions per field), and the rate did not depend on field strength (slope tests: p = 0.21 for RS and 0.79 for LTS cells). This null result is informative, because the design was sensitive: an RS rate change of 0.0073 Hz would have been detected with 80% power. FS cells did not fire in this configuration. Single noise-free runs scattered by up to about 0.04 Hz (RS) and 0.24 Hz (LTS) around the no-field run, a first sign of the network’s sensitivity to small perturbations (Section 3.9).

**Figure 6.**
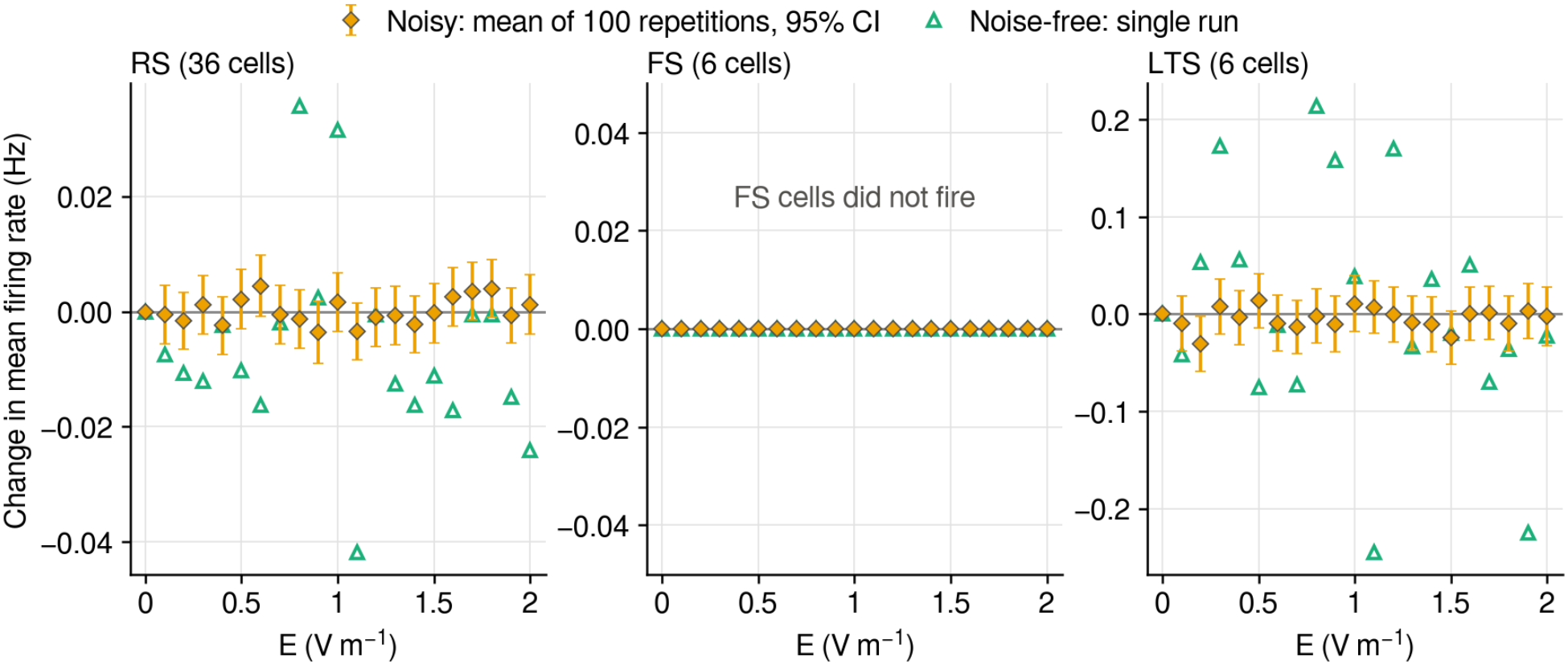
Network without plasticity. Change in mean firing rate from 0 V m^−1^ for RS, FS and LTS cells during 1 min of TI (20 Hz beat; 1.15515 nA per RS cell) at 0.1–2 V m^−1^: means of 100 noisy repetitions with 95% confidence intervals, and single noise-free runs; no field differed from 0 V m^−1^ after Holm correction. FS cells did not fire.

Strong fields affected the network only at tens to hundreds of volts per meter (figure S3). Without injected current, no cell fired below 591 V m^−1^ in either orientation. With the 40 Hz current, RS rates changed beyond the noise-free scatter from 83 V m^−1^, reaching +2.9 Hz (RS) and +36 Hz (LTS) at 800 V m^−1^, and every RS cell was phase-locked to the beat from 239 V m^−1^. Unlike the single layer-5 neuron, RS cells without current were driven harder by the perpendicular than by the parallel field at 800 V m^−1^ (21.2 versus 0.56 Hz).

### 3.7. Drive to FS cells revealed two network states

Because FS cells were silent in this configuration, we next gave them current. This revealed two network states (figure S4): an LTS state and an FS state. In the LTS state, LTS cells fired at about 46 Hz and FS cells were nearly silent, except one; in the FS state, three FS cells fired at 92–120 Hz and LTS cells were silent. With a 1 µs time step the two states alternated over FS-current steps of 0.001 nA. FS rates near 10 Hz together with LTS rates of 2–5 Hz could not be reached with a common FS current, so we used the operating point of section 2.5, at which a single FS cell fired near 10 Hz.

In 3 min noise-free runs with STDP, the network showed a second bistability. The mean RS rate settled at about 42.2 or 47.2 Hz (six runs high, nine low, two switching between levels), independently of the field. The FS cell that fired near 10 Hz after burn-in fired at about 5.4 Hz at the low level and 0.6 Hz at the high level. Whether these levels arise from the FS current, from plasticity or from both is not yet known. The burn-in, which ran without plasticity, ended at the low level.

### 3.8. With plasticity, three minutes of TI changed the network only above 200 V m^−1^

With STDP and FS drive, 3 min of TI at 0.1–100 V m^−1^ did not change the rate of any population after Holm correction (figure 7(a)). At 0.5 and 1 V m^−1^, RS rates first appeared to rise by about 0.11 Hz, with confidence intervals that included zero. With 1600 repetitions per field, the change was +0.006 Hz at 0.5 V m^−1^ (95% CI −0.031 to +0.042 Hz) and −0.002 Hz at 1 V m^−1^, and no comparison approached significance (all Holm-corrected p ≥ 0.75). From 200 V m^−1^, all three populations changed, by +0.39 Hz (RS), +0.32 Hz (FS) and +0.67 Hz (LTS) at 200 V m^−1^.

**Figure 7.**
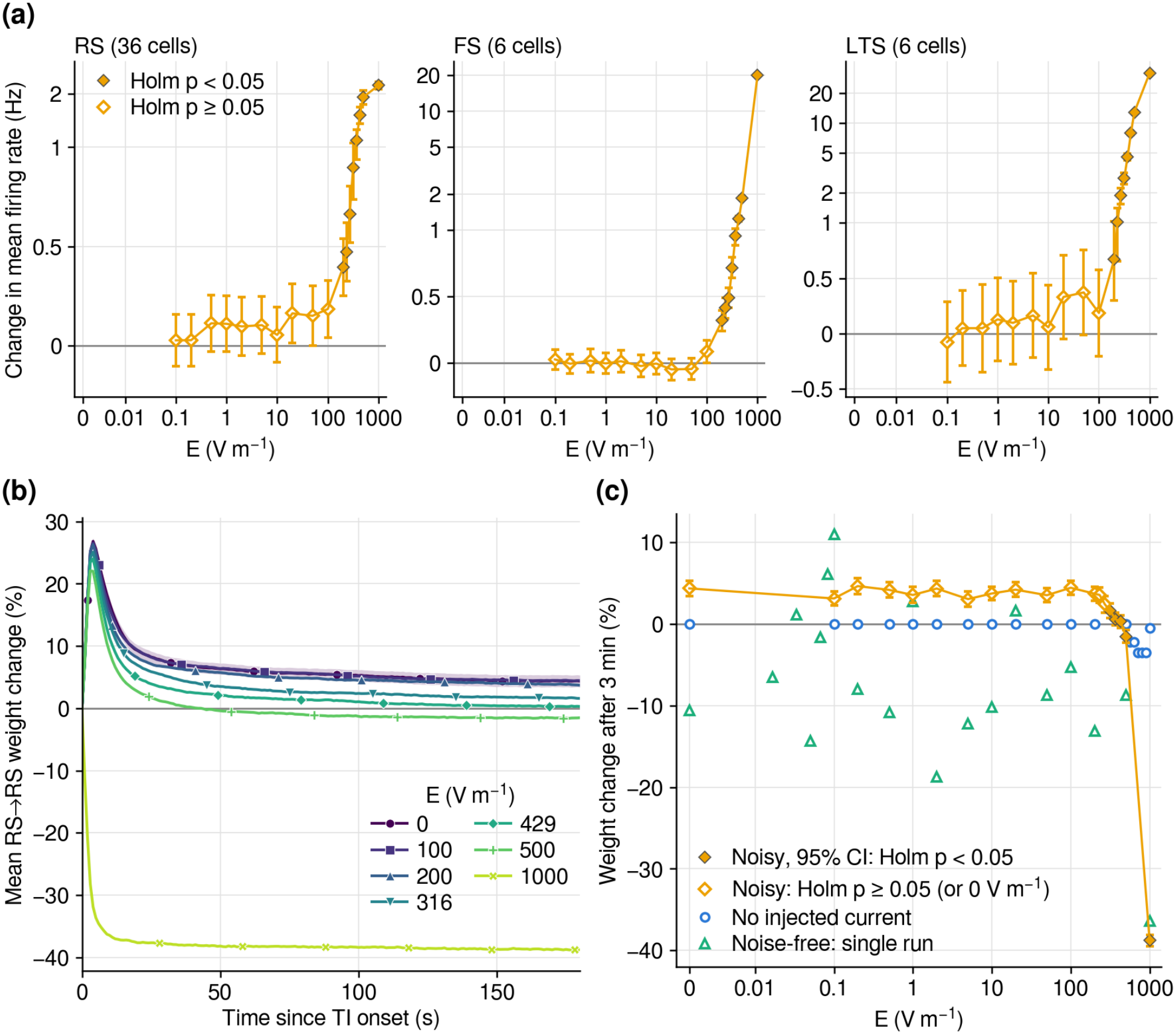
Network with STDP over 3 min. (a) Change in population firing rate from 0 V m^−1^ at 0.1–1000 V m^−1^ (logarithmic axis): means of 100 noisy repetitions with 95% confidence intervals; filled markers, Holm-corrected p < 0.05. (b) Time course of the mean RS→RS weight change at 0, 100, 200, 316, 429, 500 and 1000 V m^−1^. (c) Weight change after 3 min against field strength: noisy means, runs without injected current, and single noise-free runs.

Synaptic weights changed quickly after plasticity switched on and then relaxed (figure 7(b)). Without a field, the mean RS→RS weight rose by 26.8% within the first 4 s of TI and then drifted back to +4.35% after 3 min, still falling. Weights at 0.1–200 V m^−1^ ended where they ended without a field, whereas from 316 V m^−1^ they ended lower, down to −38.8% at 1000 V m^−1^ (figure 7(c)). In networks without injected current, which barely fired, weights changed only at the strongest fields. Single noise-free runs scattered from −19% to +11%, far more than the means moved. An apparent increase in FS phase locking at 0.0833 V m^−1^ (PLV 0.246, from 62 spikes) did not survive a rerun from a slightly perturbed state (PLV 0.023, from 1109 spikes), and we do not interpret it as an effect.

### 3.9. Without noise, the network was chaotic

Without noise, the network was chaotic (figure 8). In 30 min noise-free runs without STDP, RS cells differed from the no-field run by about 30 spikes on average: 31.1 at 0.5 V m^−1^, 27.1 at 1 V m^−1^, and 30.6 when every initial membrane potential was perturbed by 0.1 mV (standard deviation) without any field. With STDP, differences reached thousands of spikes because runs settled at different rate levels. Spike trains diverged within 0.21–0.91 s, whereas the single neuron stayed within 1 ms of its no-field train for 94–380 s. A single noise-free network run therefore cannot distinguish a field effect from chaotic divergence, which is why the 30 min network test used paired noisy repetitions.

**Figure 8.**
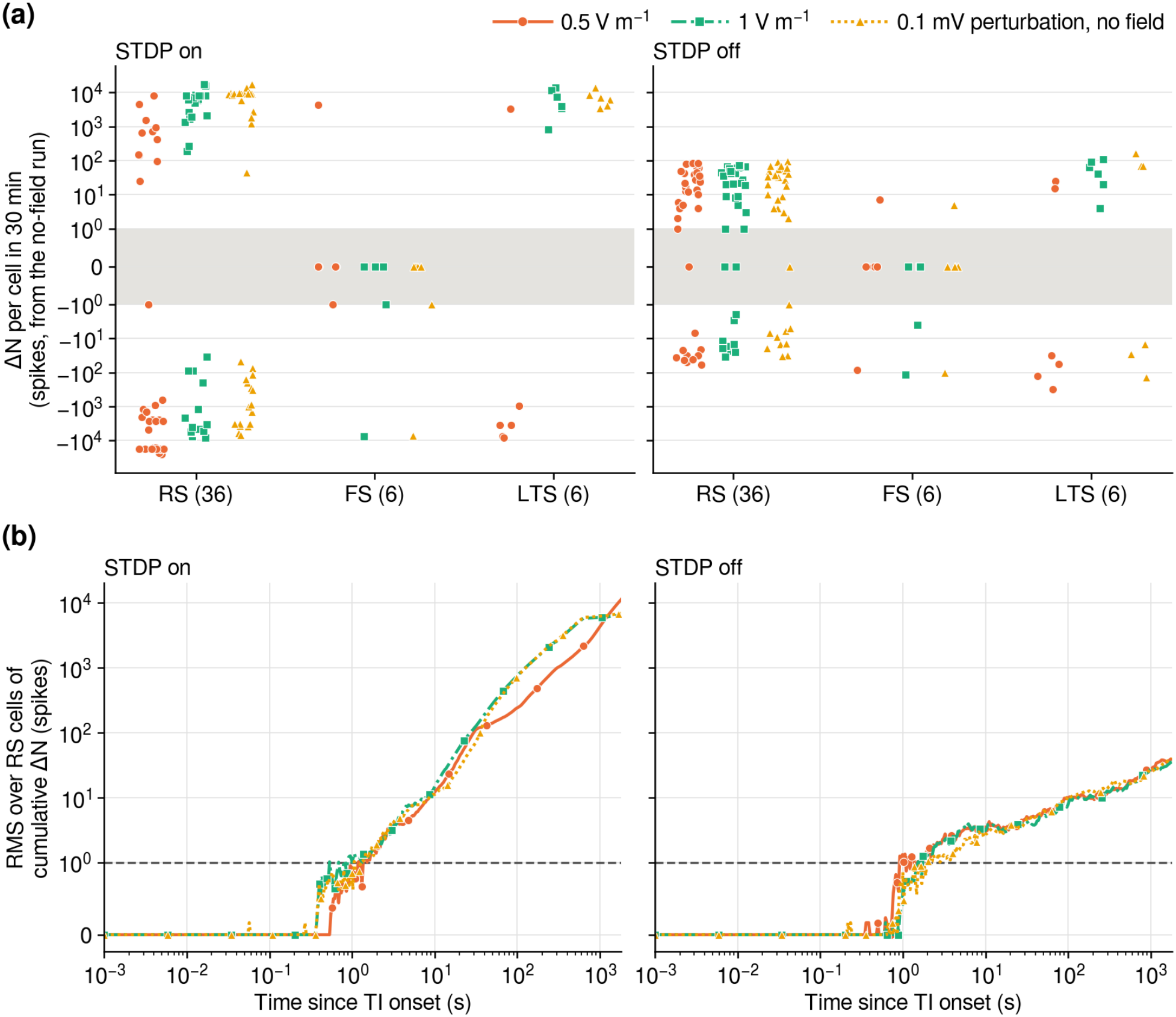
Chaos in the noise-free network. (a) Difference in 30 min spike count from the no-field run for every cell, at 0.5 and 1 V m^−1^ and for the 0.1 mV perturbation without a field, with STDP on and off; gray band, ±1 spike (the single-neuron result). (b) Growth of the spike-count difference with time since TI onset (logarithmic time axis); dashed line, one spike.

### 3.10. Thirty minutes of TI at 0.5–1 V m^−1^ had no detectable network effect

Over 30 min, a duration used in human sessions [6], TI at 0.5 and 1 V m^−1^ had no detectable effect on the network (figure 9; table 3). Without STDP, the change in spikes per RS cell was +2.21 at 0.5 V m^−1^ and −0.11 at 1 V m^−1^, with 95% confidence intervals within −2.51 to +4.57 spikes. A change of 3.4 spikes would have been detected. The network was somewhat more variable than the single neuron (−1.31 to +0.65 spikes) but likewise showed no effect. With STDP, the spread of repetitions was 97 times larger because each run settled at one of two RS rate levels, so only changes larger than about 356 spikes per cell could have been detected.

**Figure 9.**
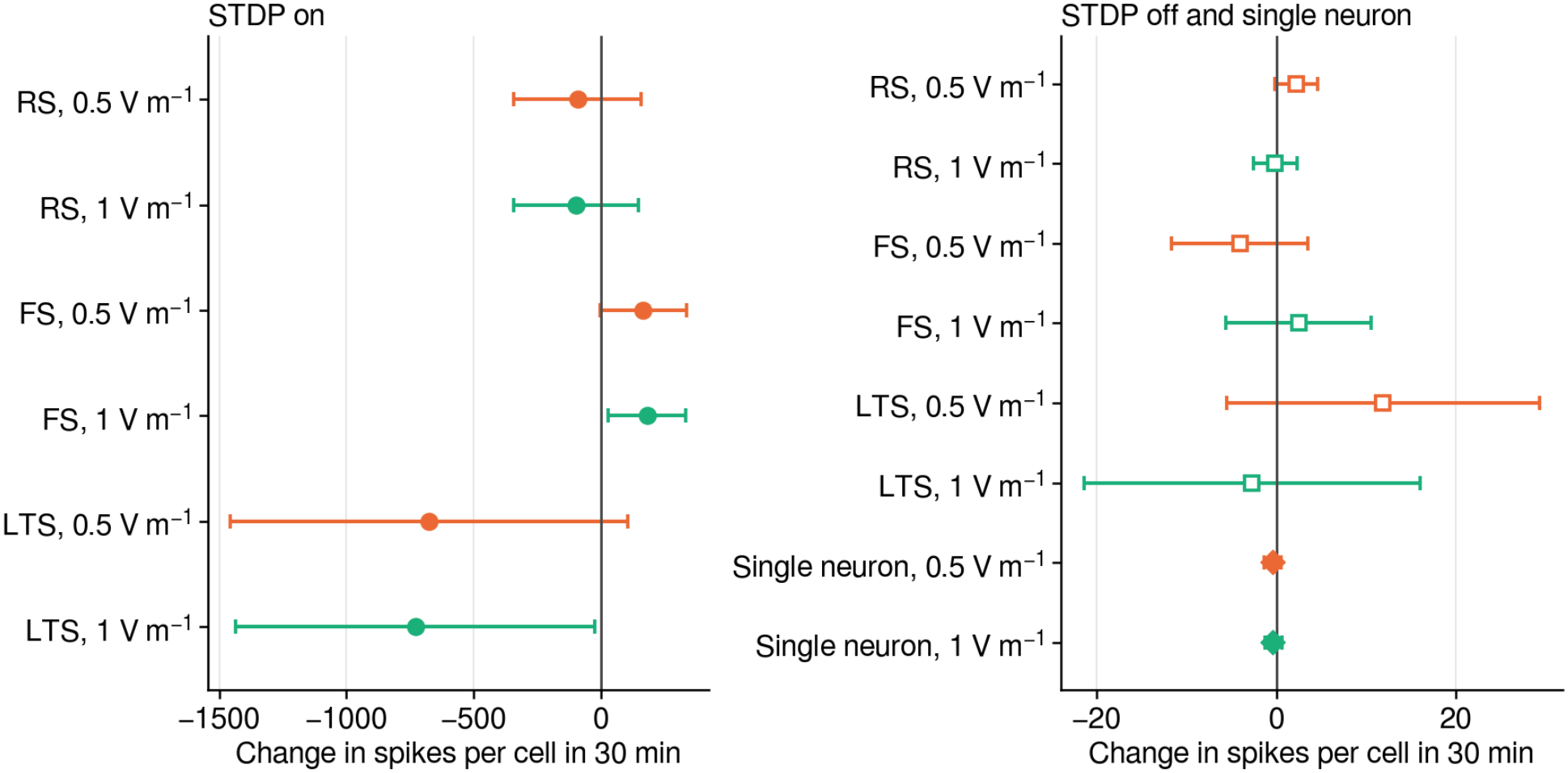
Thirty-minute network test. Change in spikes per cell over 30 min at 0.5 and 1 V m^−1^ (20 Hz beat; 100 noisy repetitions per field, seeds paired), with 95% confidence intervals, for each population with STDP off and on, and for the single neuron.

The FS and LTS confidence intervals at 1 V m^−1^ narrowly excluded zero before correction. The FS comparison reached p = 0.041 after correction for the two fields but was not significant after correction for all six tests or in a rank test, so we do not regard it as reliable. Without a field, the mean RS→RS weight ended 2.0% above its initial value and was still drifting.

## 4. Discussion

This study tested whether TI at human-realistic field strengths changes the firing of a validated layer-5 pyramidal neuron model and of a cortical excitatory–inhibitory network. We found that a quiescent neuron fired only at 205–239 V m^−1^ along its axis, and not at all across it up to 800 V m^−1^. At 0.5–1 V m^−1^ with a 20 Hz beat, an active neuron changed by at most one spike in 30 min, a change undetectable against modest current noise. With the carrier alone, it lost at most three spikes. A full axon arbor made the neuron respond to strong fields from about 60 V m^−1^ but reduced, rather than increased, its weak-field slowing. At weak fields, the 48-cell network showed no detectable change after 1, 3 or 30 min, with or without STDP. TI effects on individual neurons therefore exist at realistic strengths but are small, and TI effects on network activity, if they exist, require mechanisms beyond those captured by these compartmental models.

Without an axon, our activation thresholds lie at the upper end of, or just above, those of realistic cortical neuron models (75–230 V m^−1^) [15], and they overlap the peak fields of electroconvulsive therapy [54]. They exceed the cortical field of conventional 2 mA stimulation by a factor of about 260–300 [1], and the fields predicted at deep TI targets in optimized human head models (0.24–0.37 V m^−1^) [8] by a factor of about 550–1000. They are consistent with the finding that at least 1 V m^−1^ is needed to affect spiking in rats [10], and with the weak effects of TI on single neurons in macaques [7].

The mechanism analysis supports the view that ion channels, rather than passive membrane filtering, demodulate TI [12, 13], and it adds a feature specific to this neuron. Averaged between spikes, the kilohertz field added outward Kv3.1 and SK current, which tends to stabilize the membrane. Because Ca^2+^ cleared slowly (369 ms), SK stayed open through the troughs of the envelope, so beats were no more effective than the carrier alone. This suggests a testable prediction: neurons with faster Ca^2+^ clearance or smaller Kv3.1 and SK conductances should follow the TI envelope more readily.

Two further single-neuron results bear on how far these conclusions generalize. Weak fields slightly accelerated the neuron firing at 2 Hz but slowed it at 40 Hz. The mechanism of this rate dependence, which the mean currents of section 3.4 do not explain, remains to be analyzed. The absence of firing with perpendicular fields agrees with the orientation dependence of somatic polarization [21]. RS cells in the network, however, were driven harder by perpendicular fields, so orientation rules derived from one morphology should not be generalized to others.

In detailed cortical neuron models, the lowest thresholds belong to axon terminals [16], which also polarize two to three times more than somata [17], so the lack of an arbor was the main structural limitation of the reduced neuron. Adding the arbor shifted the onset of strong-field effects to about 60 V m^−1^. This matches the threshold of a quiescent intact Blue Brain layer-5 cell on the same field grid (61.3 V m^−1^) and is close to the range reported by Wang et al [15], so the arbor reconciled the reduced neuron with full-morphology models. At weak fields, however, it reduced the slowing by about 30% and kept the 30 min spike count with a 20 Hz beat within one spike of the no-field run. The weak-field conclusion is therefore robust to this omission. Why the arbor reduces weak-field slowing is not yet known. The doubling of the rheobase, from 0.0344 to 0.0727 nA, suggests that the arbor loads the soma electrically, a hypothesis that recordings of axial and axonal currents could test.

The network did not detectably amplify weak TI fields, although weak low-frequency fields can entrain active networks at strengths that barely polarize single neurons [23–25], and in cortical slices responses to TI depend largely on the network [22]. We see three possible explanations for this null result. First, the kilohertz carrier must itself be demodulated by each membrane, and in our neurons the demodulated effect at 1 V m^−1^ is minute. Recurrent amplification of a near-zero input remains near zero. We consider this explanation likely. It is consistent with the roughly 60 V m^−1^ that Esmaeilpour et al needed to modulate gamma oscillations with a 1 kHz carrier [9]: our network changed only from 83 V m^−1^ (1 min, with drive) or 200 V m^−1^ (3 min, with STDP). Second, the interneuron route proposed from cortical slices may not have been engaged. Caldas-Martinez et al attributed off-target suppression to inhibition of pyramidal neurons by parvalbumin-expressing interneurons [22], and because the FS cells in our network fired sparsely at the operating point, that route was not fully tested here. Third, our network may be too small (48 cells), and its background activity, modeled as current noise rather than synaptic bombardment, too unlike that of the larger, spontaneously active networks that respond to fields that barely polarize single cells [23, 24]. The second and third explanations remain questions for future work.

The chaotic dynamics of the noise-free network carry a methodological lesson. Spike trains diverged within 1 s, and a 0.1 mV perturbation changed 30 min spike counts as much as a 1 V m^−1^ field. Comparisons of single deterministic runs therefore reflect chaotic divergence rather than the effect of stimulation. Weak-field network studies should use many noisy repetitions, paired by seed where conditions are compared, and should report minimum detectable effects alongside null results.

Plasticity could, in principle, let weak fields accumulate an effect that firing rates do not show. STDP produced a rapid potentiation after onset (+26.8% within 4 s), followed by a slow relaxation (+4.35% at 3 min and +2.0% at 30 min) that fields up to 200 V m^−1^ did not alter. With STDP, each network run settled at one of two RS rate levels, which increased the spread of 30 min spike counts 97-fold, so that only effects above about 356 spikes per cell were detectable. The plasticity arm therefore provides no evidence for an effect, but it is not evidence of absence. Because stimulation shifts spike timing more than spike rate [7, 11], timing-dependent plasticity remains a plausible route for lasting effects of TI. The classic pair-based rule we used omits the dependence of plasticity on firing rate, postsynaptic voltage and Ca^2+^ [55–57], which may matter at the 40 Hz rates simulated here.

This study has several limitations. A model’s level of detail must suit the question [58], and because different parameter sets can produce similar behavior [59], models must be validated against experimental data. First, the single neuron is a reduced, 15-compartment version of a rat model, retuned within published bounds; its reference current is half that of the original model, and some ungated features remain outside their targets. The added axon comes from a Blue Brain model derived from juvenile rats [16], and human pyramidal neurons have more complex dendrites and faster action-potential onsets than rodent neurons [16]. Second, we applied spatially uniform, collinear, quasi-static fields, whereas realistic TI fields vary in space and their total field vector rotates where the component fields are not aligned [15]. Third, we modeled cortical neurons and a somatosensory network, whereas human TI studies have targeted the hippocampus and striatum [5, 6]. The cortex is, however, where the strongest unmodulated carrier acts [9].

Fourth, the network is small (48 cells), its cells do not yet have axons, and its FS cells fired sparsely at the operating point. The origin of its bistable RS rates is unknown, background activity was modeled as current noise rather than synaptic bombardment, and running it at 36 °C shifted one of the original rhythms from 24 to 16 Hz. Fifth, plasticity was limited to a pair-based rule on RS→RS synapses, active only during stimulation; weights had not reached a steady state after 30 min, inhibitory plasticity and homeostasis were absent, and after-effects were not simulated. Sixth, protocol B, the only time-step check with the baseline current and with fields as weak as 2 V m^−1^, was not run for the network, and no time step passed every strong-field point in every network model. Seventh, in a 5 min single-neuron run, 55 of 252 conditions of the noisy grid differed from the corresponding 1 min results by more than three standard errors, a discrepancy we cannot yet explain. Finally, we simulated at most 30 min, whereas human protocols are repeated across sessions and days.

At field strengths that reach the human brain, the direct effects of TI on cortical pyramidal neurons appear negligible over a session, and a small cortical network does not detectably amplify them. If the effects reported in humans [5, 6] are mediated by neural activity, they must arise from mechanisms not represented here. Alternatively, weak TI may have little direct effect on networks, as recordings in macaques suggest [7]. Both possibilities deserve direct experimental tests. Strong-field responses, even with an axon arbor, remain far above what can be applied tolerably through the scalp [15].

Several extensions follow directly from this work. A version of the network in which every cell has a Blue Brain axon, with synapses triggered from axon terminals, has been implemented and validated against NEURON, and will test whether axons change the network result. Larger, spontaneously active networks, which respond to fields that barely polarize single cells [23, 24], should be examined, as should models of the deep targets of human TI, such as hippocampal and striatal neurons. Plasticity should be followed to a steady state with richer rules, under head-model-derived fields that include rotation and varying amplitude ratios. Meanwhile, we recommend that modeling studies of weak-field stimulation report field strength as the envelope peak, include a Na^+^-removed control to exclude detector artifacts, verify time steps under strong fields, and quantify effects with paired noisy repetitions and minimum detectable effects.

## 5. Conclusion

In the models studied here, TI at human-realistic field strengths was too weak to change the firing of cortical pyramidal neurons appreciably over a session. In a validated layer-5 pyramidal neuron model, TI drove firing only at 205–239 V m^−1^ without an axon, and changed responses from about 60 V m^−1^ with a full axon arbor. Both values lie far above the 0.24–0.8 V m^−1^ reported for human TI and tES. At 0.5–1 V m^−1^ with a 20 Hz beat, the neuron changed by at most one spike in 30 min, and a 48-cell cortical network, with or without STDP, did not detectably amplify this effect. Network-level effects of TI at human-realistic strengths, if they occur, require mechanisms beyond those modeled here. A network in which every cell has an axon, already implemented, will test whether axons change this result.

## Author contributions

JWB (Conceptualization, Investigation, Writing – review & editing, Supervision, Funding acquisition)

VP (Conceptualization, Methodology, Software, Investigation, Formal analysis, Validation, Writing – original draft)

## Ethical statement

This study used computational models only and involved no human participants or animals.

## Acknowledgments

This work was supported by the National Institutes of Health (NIH) through National Institute of Mental Health grant R21MH140210 and National Institute on Drug Abuse grant R21DA062805 to JWB. The authors acknowledge the Indiana University Pervasive Technology Institute for providing supercomputing and storage resources that have contributed to the research results reported within this paper. This research was supported in part by Lilly Endowment, Inc., through its support for the Indiana University Pervasive Technology Institute, and by Anthropic PBC via the Claude for Science trial program to JWB.

## AI disclosure statement

The authors used Claude (Anthropic) in two ways. Claude Code with Claude Opus 5.5, run on a local server from September to December 2026, wrote or revised the simulation, analysis and plotting code under the authors’ direction. This covered the retuning of the neuron model, the GPU solvers, the port of the Vierling-Claassen et al (2010) network, the axon-arbor models and the job scripts for the Indiana University clusters. Claude Code also ran the local simulations and the analyses, made the plots and the slides from which this manuscript was drafted, and filled in Methods details from the code and the authors’ decision records. The authors chose the neuron models and the questions, set or approved the protocols, parameter ranges and statistical methods, approved the implementation plans, and ran the cluster jobs. Claude (Opus 5.5, December 2026, accessed through claude.ai) then drafted the outline and the full text from these slides, results and plots, revised it for style and internal consistency, screened it for overlap with the cited papers, and wrote the figure captions. It also assembled the existing plots into lettered figures and cropped slide titles from them; it did not change any plotted data. It formatted the reference list in the journal’s style and checked bibliographic details against PubMed records and the full texts of the cited papers. The authors checked every number against the simulation outputs, every reference against its source and every figure against the underlying data, revised the text, and take full responsibility for the content of this article and for the code.

## Data availability statement

The data that support the findings of this study are openly available. The simulation, analysis and plotting code and the paper’s processed outputs are available at https://github.com/vparakka/ti-neuron-network-models under the GNU General Public License v3.0 (archived as version 1.0.0 on Zenodo [60], doi: 10.5281/zenodo.25109062); its file docs/PAPER_MAP.md links each figure and table to the code and results behind it. Raw run outputs are not included, but every protocol uses seeded noise and can be rerun with the commands in docs/PROTOCOLS.md. The single-neuron model is a reduced, retuned version of the model of Hay et al [19] (ModelDB 139653) and needs no third-party files. The network uses the model files of Vierling-Claassen et al [38] (ModelDB 141273). The axon-arbor model uses mechanisms of Aberra et al [16] (ModelDB 241165) and of the Blue Brain portal [46–48], and the code and Blue Brain cells, including L5_TTPC2_cADpyr232_1, distributed by Wang et al [15] in the Duke Research Data Repository [61] (doi: 10.7924/r4n87d05r). These third-party files are not redistributed: the repository gives scripts or instructions to download them, with checksums, and they remain under their providers’ terms.

## Supplementary material

Figures S1–S4 and tables S1–S3 are provided as supplementary material.

