## Supplementary material for "Temporal interference stimulation at human-realistic field strengths has weak effects on a layer-5 pyramidal neuron model and no detectable effect on a cortical network model"

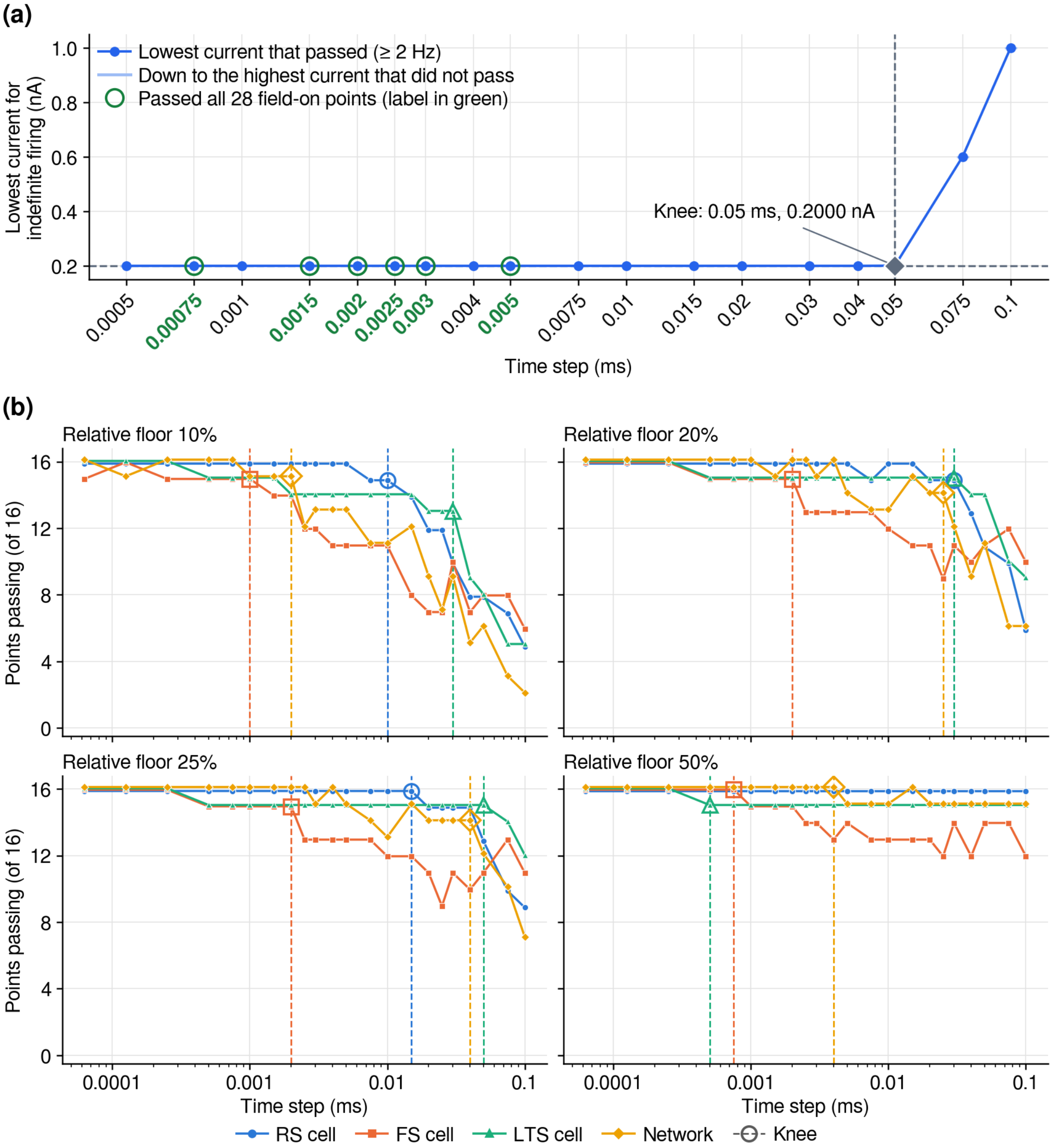


**Figure S1.** Time-step checks. (a) Single neuron without a field: lowest current giving indefinite firing at ≥2 Hz against time step; the diamond marks the knee. Rings and green labels mark the time steps that passed all 28 points of the field-on check (protocols A and B, 10% floor); the check was not run, or gave no result, at 0.075 and 0.1 ms. (b) Protocol A for the isolated RS, FS and LTS cells and the network at 36 °C, without injected current: points passing, of 16, against time step at relative tolerance floors of 10, 20, 25 and 50%, with 0.03125 µs as the reference step. Rings and dashed lines mark each curve’s knee; lines are offset vertically by ±0.12 so that they do not hide each other.

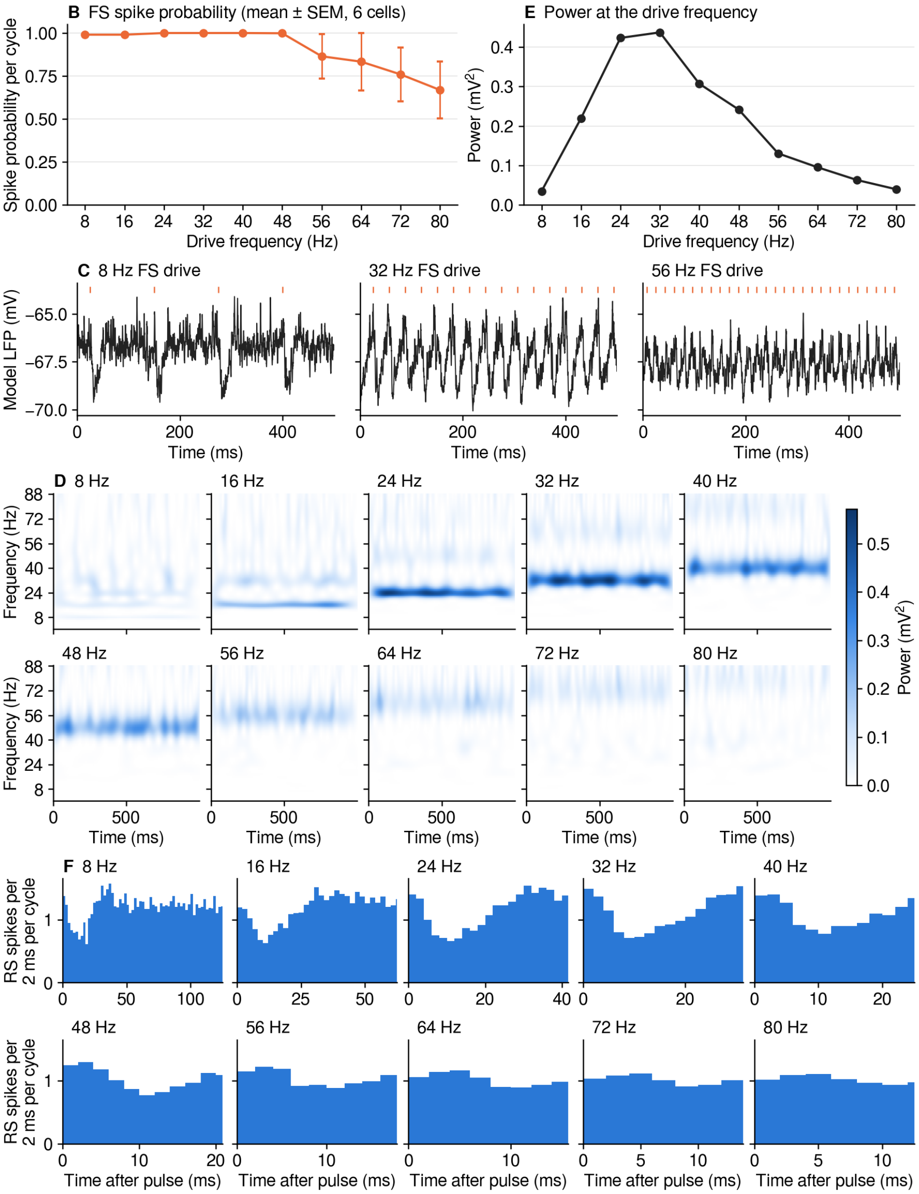



**Figure S2.** Replication of the network simulations of Vierling-Claassen et al [38]. (a) Their figure 3 at 30 °C. (b) Their figure 6 at 30 °C. (c) The figure 6 simulations at 36 °C.

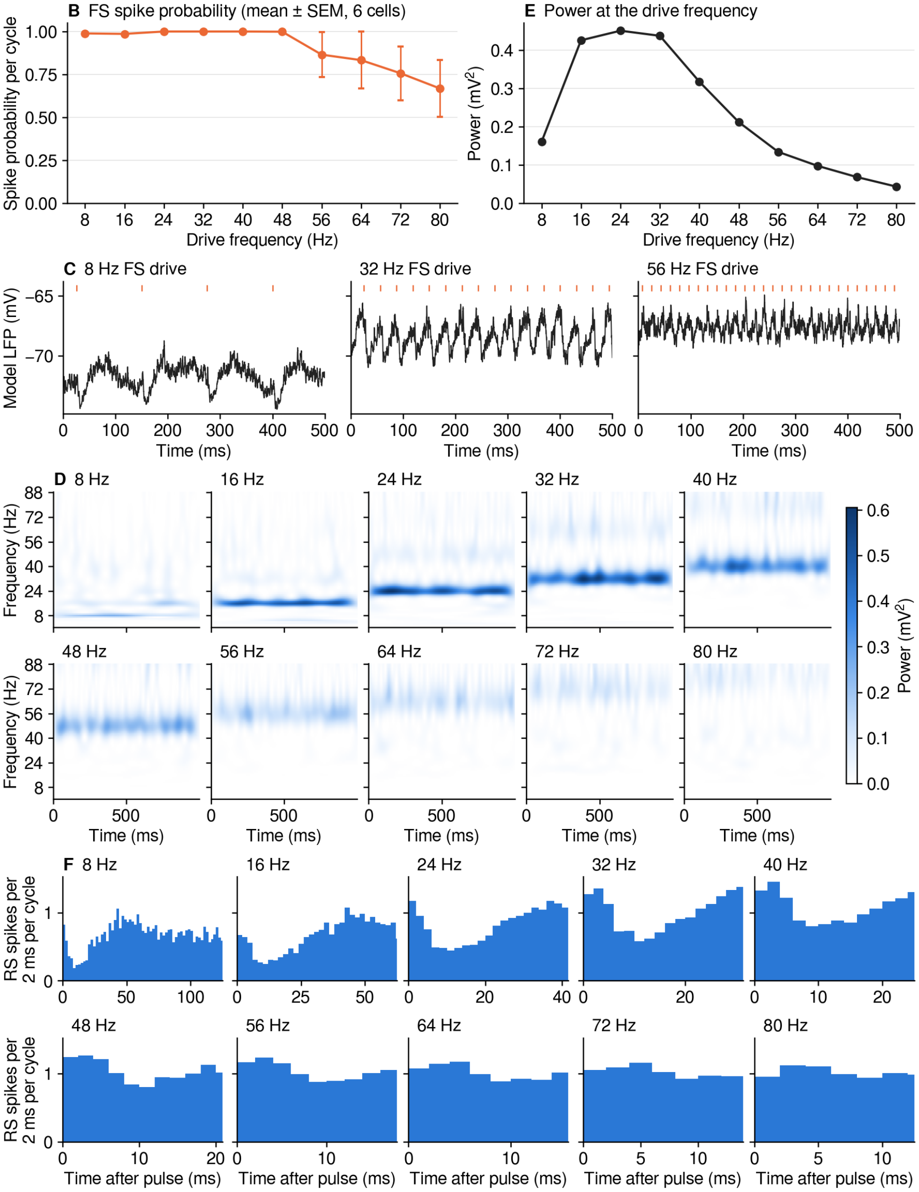


**Figure S2 (continued).** (b) Their figure 6 at 30 °C.

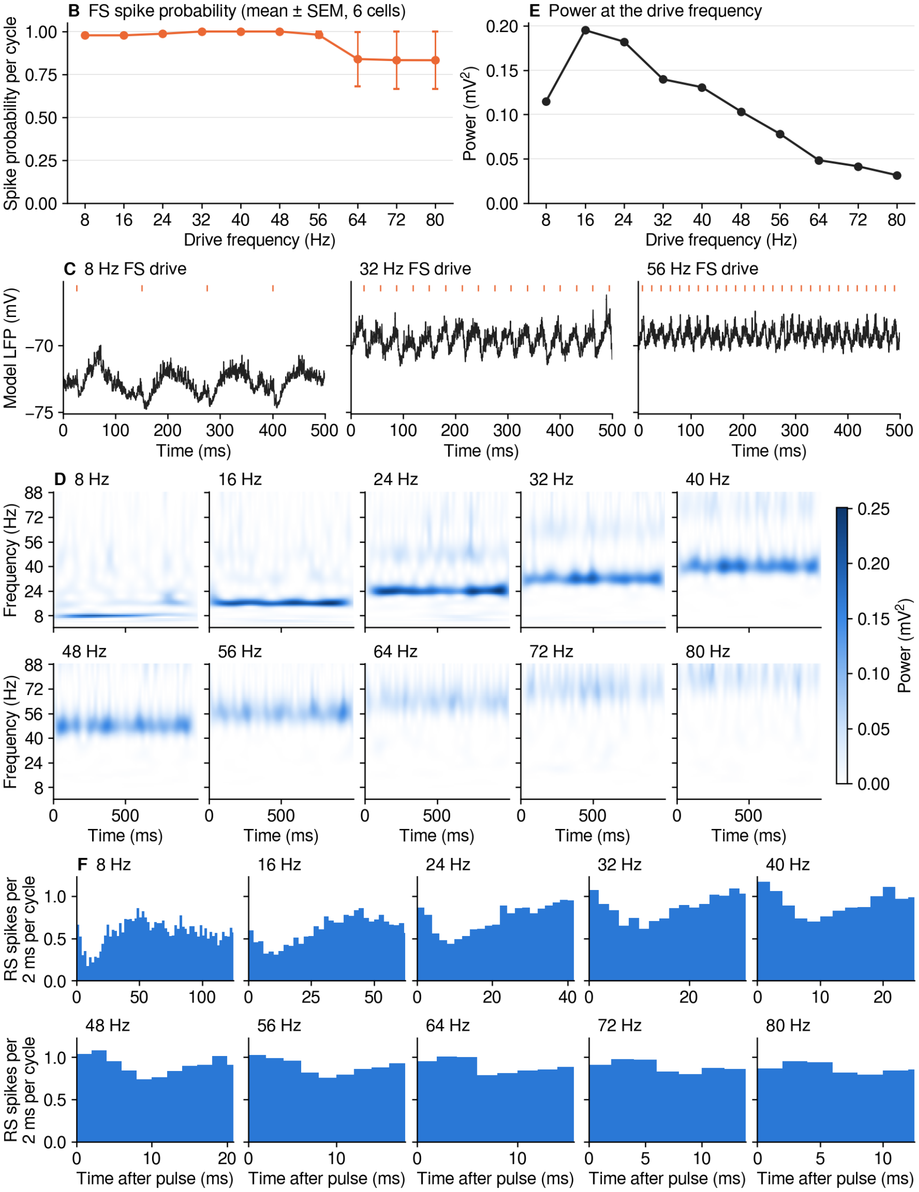


**Figure S2 (continued).** (c) The figure 6 simulations at 36 °C.

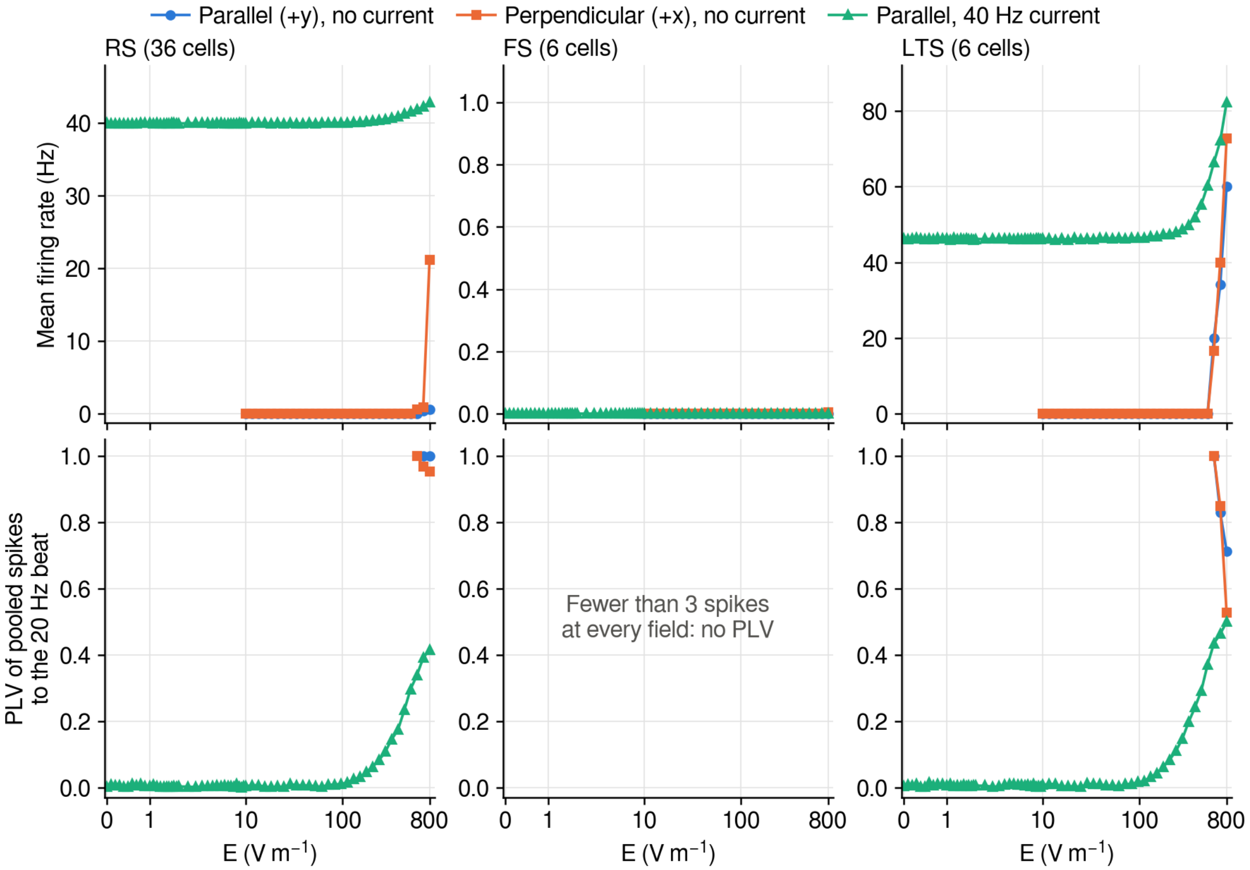


**Figure S3.** Network responses to strong fields during 1 min of TI: parallel and perpendicular fields without injected current, and parallel field with the 40 Hz current; firing rates and phase locking.

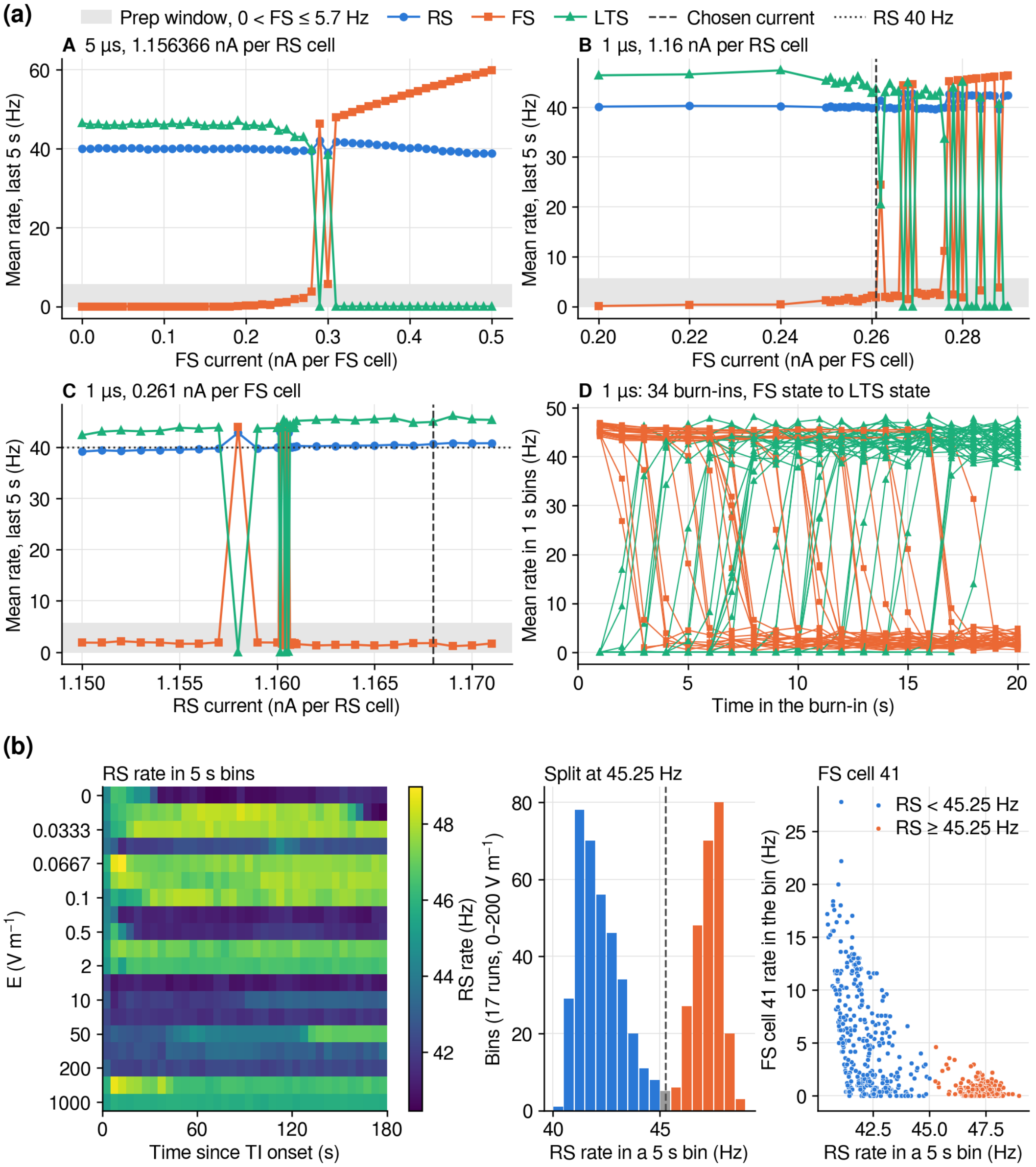


**Figure S4.** Network states. (a) Mean rates over the last 5 s of each run against the current to each FS cell, at time steps of 5 μs (A) and 1 μs (B), and against the current to each RS cell with 0.261 nA per FS cell at 1 μs (C); FS and LTS rates in 1 s bins during the 34 burn-ins at 1 μs that switched from the FS state to the LTS state (D). (b) The two RS rate levels in noise-free 3 min runs with STDP.

**Table S1.** Compartments of the reduced neuron. x is the somatodendritic axis (apical positive) and y the lateral axis; positions are compartment centers. Axial resistivity was 100 Ω cm in every compartment [19].

| Compartment | Region | Length (μm) | Diameter (μm) | $c_m$ (μF $cm^{-2}$) | Parent | Center x, y (μm) | Path distance from soma center (μm) | Area ($μm^2$) |
|---|---|---|---|---|---|---|---|---|
| Soma | Soma | 20 | 20 | 1 | — | 0, 0 | 0 | 1256.6 |
| AIS 1 | AIS | 25 | 1.5 | 1 | Soma | −22.5, 0 | 22.5 | 117.8 |
| AIS 2 | AIS | 25 | 1.0 | 1 | AIS 1 | −47.5, 0 | 47.5 | 78.5 |
| Trunk 1 | Apical | 160 | 5.0 | 2 | Soma | 90, 0 | 90 | 2513.3 |
| Trunk 2 | Apical | 160 | 4.25 | 2 | Trunk 1 | 250, 0 | 250 | 2136.3 |
| Trunk 3 | Apical | 160 | 3.5 | 2 | Trunk 2 | 410, 0 | 410 | 1759.3 |
| Trunk 4 | Apical | 160 | 2.75 | 2 | Trunk 3 | 570, 0 | 570 | 1382.3 |
| Trunk 5 | Apical | 160 | 2.0 | 2 | Trunk 4 | 730, 0 | 730 | 1005.3 |
| Tuft 1 | Tuft | 100 | 1.0 | 2 | Trunk 5 | 853.3, −41.1 | 860 | 314.2 |
| Tuft 2 | Tuft | 100 | 0.8 | 2 | Tuft 1 | 942.8, −85.8 | 960 | 251.3 |
| Tuft 3 | Tuft | 100 | 0.7 | 2 | Trunk 5 | 853.3, 41.1 | 860 | 219.9 |
| Basal 1a | Basal | 100 | 2.0 | 2 | Soma | −22.3, −55.7 | 60 | 628.3 |
| Basal 1b | Basal | 100 | 1.5 | 2 | Basal 1a | −22.3, −130.7 | 160 | 471.2 |
| Basal 2a | Basal | 100 | 2.0 | 2 | Soma | −22.3, 55.7 | 60 | 628.3 |
| Basal 2b | Basal | 100 | 1.5 | 2 | Basal 2a | −22.3, 130.7 | 160 | 471.2 |

**Table S2.** The 18 retuned parameters: Hay et al's values and limits [19], the factor found by the optimization and the final value. Conductances are in S $cm^{-2}$; τ_decay and γ are the decay time constant and the free fraction of the $Ca^{2+}$ pool.

| Region | Parameter | Hay et al | Factor | Final | Limits [19] |
|---|---|---|---|---|---|
| Soma | NaT | 2.04 | 0.3935 | 0.8027 | 0–4 |
| Soma | NaP | 0.00172 | 0.8799 | 0.001513 | 0–0.01 |
| Soma | Kp | 0.00223 | 0.5961 | 0.001329 | 0–1 |
| Soma | Kt | 0.0812 | 0.9867 | 0.08012 | 0–0.1 |
| Soma | Kv3.1 | 0.693 | 0.5987 | 0.4149 | 0–2 |
| Soma | CaHVA | 0.000992 | 0.9114 | 0.000904 | 0–0.001 |
| Soma | CaLVA | 0.00343 | 0.6535 | 0.002241 | 0–0.01 |
| Soma | SK | 0.0441 | 0.6214 | 0.02740 | 0–0.1 |
| Soma | τ_decay (ms) | 460 | 0.8020 | 368.9 | 20–1000 |
| Soma | γ | 0.000501 | 0.9980 | 0.000500 | 0.0005–0.05 |
| Apical | NaT | 0.0213 | 0.4798 | 0.01022 | 0–0.04 |
| Apical | Kv3.1 | 0.000261 | 1.3452 | 0.000351 | 0–0.04 |
| Apical | CaHVA (hot zone) | 0.000555 | 3.0327 | 0.001683 | 0–0.005 |
| Apical | CaLVA (hot zone) | 0.0187 | 3.2806 | 0.06135 | 0–0.2 |
| Apical | SK | 0.0012 | 1.1281 | 0.001354 | 0–0.01 |
| Apical | Im | $6.75 × 10^{-5}$ | 0.4425 | $2.99 × 10^{-5}$ | 0–0.001 |
| Apical | τ_decay (ms) | 122 | 1.2036 | 146.8 | 20–200 |
| Apical | γ | 0.000509 | 1.7095 | 0.000870 | 0.0005–0.05 |

**Table S3.** TI thresholds ($V\ m^{-1}$) of intact Blue Brain cells from Wang et al [15] (clone 1): the weakest field on the grid giving at least one spike in 1 s of TI (20 Hz beat, no injected current, 36 °C, time step 5 µs). The stub consists of the published model's two 30 µm axon sections.

| Cell | Field direction | Full axon | Stub | No axon |
| --- | --- | --- | --- | --- |
| L5 TTPC2 | Along | 61.3 | 437.1 | 1258.8 |
| L5 TTPC2 | Across | 130.5 | 1464.1 | 1464.1 |
| L2/3 pyramidal | Along | 176.5 | 2679.7 | 2303.9 |
| L2/3 pyramidal | Across | 151.8 | 2303.9 | 3116.8 |
